# AlphaFit: Memory-efficient AlphaFold 3 for long proteins and complexes on small GPUs

**DOI:** 10.64898/2026.12.16.774640

**Authors:** Mohammad Hemmati, Kourosh Zarringhalam

**Affiliations:** College of Science and Mathematics, University of Massachusetts Boston, Boston, MA, USA; Center for Personalized Cancer Therapy, University of Massachusetts Boston, Boston, MA, USA

**Keywords:** AlphaFold 3, protein structure prediction, protein complexes, GPU memory, memory-efficient inference

## Abstract

**Motivation:** AlphaFold 3 (AF3) predicts biomolecular structures with high accuracy, but its inference memory grows quadratically with input length, so long proteins and large complexes exceed the memory of most GPUs. CUDA unified memory can accommodate larger inputs, at a substantial cost in inference time.

**Results:** We present AlphaFit, a drop-in framework for the official AF3 that runs inference as four separately compiled stages, using compiler estimates to fit each stage to the available GPU memory. AlphaFit increased the largest input from 1,152 to 2,944 tokens with an 8 GB memory budget, from 2,048 to 4,736 with 16 GB and from 3,072 to 7,424 on a 40 GB GPU. Above the original limits AlphaFit was faster than AF3 with unified memory, with median speed-ups of 1.6–5.3-fold per budget and 7–11-fold for the longest inputs that both completed. For models paired by seed and sample, AlphaFit and AF3 had median TM-scores of 0.993–0.999, higher than the corresponding medians between AF3 predictions from different seeds or samples (0.891–0.955). Within an 8 GB budget, AlphaFit folded inputs for which original AF3 needed a 40 GB GPU.

**Availability and implementation:** AlphaFit is available at https://github.com/hemmati-mo/AlphaFit under CC BY-NC-SA 4.0. It contains no model parameters; AF3 weights are obtained from Google DeepMind.

**Supplementary information:** Supplementary data are available with this preprint.

## Introduction

AlphaFold 2 transformed protein structure prediction by achieving high accuracy from amino acid sequences (Jumper et al., 2021). Its successor, AlphaFold 3 (AF3), extended structure prediction to biomolecular complexes (Abramson et al., 2024). Researchers have used AF3 to model how proteins interact with one another and with other molecules, for example the recognition of STING by the COPII cargo receptor SEC24C (Lyu et al., 2026) and the binding of patient autoantibodies to type I interferons (Fournier et al., 2026).

Two computational costs limit AF3 at scale. The first is the time needed to build multiple sequence alignments (MSAs), which accounted for 70–90% of end-to-end runtime for complex inputs in one workload characterization (Kim et al., 2025). AlphaFast shortens this step with GPU-accelerated MMseqs2 searches (Perry et al., 2026), and earlier tools such as ColabFold (Mirdita et al., 2022) and MassiveFold (Raouraoua et al., 2024) made AlphaFold more accessible and faster to run at scale. The second cost is GPU memory during inference, which remains an open problem for the official AF3 implementation. For an input of *N* tokens, each of AF3’s 48 Pairformer blocks updates an *N*× *N* array with 128 channels, and the memory for this pair representation and its intermediates grows with *N* ^2^. Because these arrays must fit in GPU memory, the GPU sets a hard limit on input size: in our measurements, original AF3 running entirely in GPU memory was limited to 1,152 padded tokens with an 8 GB memory budget, 2,048 with 16 GB and 3,072 on a 40 GB A100 (Table 1). These limits restrict AF3 for long proteins and large complexes, especially for researchers who rely on workstation or laptop GPUs with 8–16 GB. For instance, the 2,608-token polyketide synthase homodimer 8BY8 exhausted the memory of the 24 GB A30 with unified memory disabled.

**Table 1.**
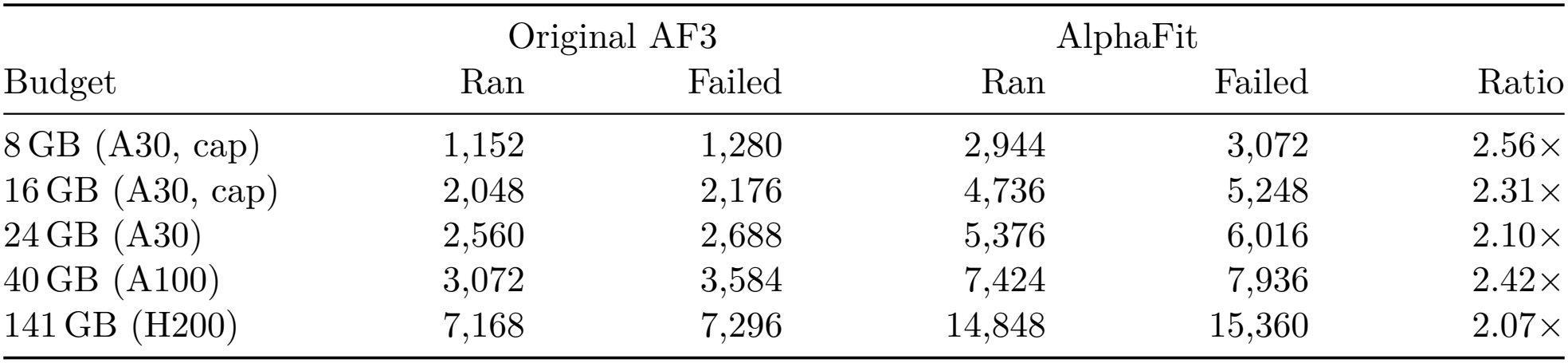
Largest completed input and smallest observed out-of-memory failure, in padded tokens, with unified memory disabled. The ratio compares the largest completed sizes. The 8 and 16 GB budgets were memory caps on an A30.

|  | Original AF3 |  | AlphaFit |  |  |
| Budget | Ran | Failed | Ran | Failed | Ratio |
|---|---|---|---|---|---|
| 8 GB (A30, cap) | 1,152 | 1,280 | 2,944 | 3,072 | 2.56× |
| 16 GB (A30, cap) | 2,048 | 2,176 | 4,736 | 5,248 | 2.31× |
| 24 GB (A30) | 2,560 | 2,688 | 5,376 | 6,016 | 2.10× |
| 40 GB (A100) | 3,072 | 3,584 | 7,424 | 7,936 | 2.42× |
| 141 GB (H200) | 7,168 | 7,296 | 14,848 | 15,360 | 2.07× |

AF3 extends its input range through CUDA unified memory, which moves data between host and GPU memory on demand (Google DeepMind, 2024). When the working set exceeds GPU memory, repeated transfers can slow inference substantially (Shao et al., 2022), which limits unified memory for repeated predictions and large screens.

Efforts to reduce memory in protein structure prediction have targeted other models or settings. Fold-CP (Lin et al., 2026) and FastFold (Cheng et al., 2024) distribute pair computations across several GPUs, and MegaFold reduces memory during training (La et al., 2025). For single-GPU inference, OpenFold provides low-memory and offloading modes for AlphaFold 2 (Ahdritz et al., 2024), AutoChunk chunks operators automatically (Zhao et al., 2024), and LMI4Boltz combines chunking and host offloading for Boltz-2 (Litfin et al., 2025). The AF3 reproduction OpenFold3 provides a low-memory mode with fused triangle kernels (OpenFold Consortium, 2025; NVIDIA, 2025), Protenix-Mini uses a smaller network and fewer diffusion steps (Gong et al., 2025), and LightNobel quantizes activations on a dedicated accelerator (Han et al., 2025). Others drop the pair representation: SimpleFold2 replaces the Pairformer with general-purpose transformers, partly because AlphaFold-style models reach memory limits on long multi-chain complexes (Wang et al., 2026), whereas AlphaFit keeps AF3’s architecture and fits it to the GPU. To our knowledge, none of these approaches reduces the single-GPU inference memory of the official AF3 implementation and weights, a limit felt most by researchers with GPUs of 8–16 GB. For these users, the available option remains unified memory.

Here we present AlphaFit, a drop-in framework for the official AF3 implementation. AlphaFit runs AF3 inference as four separately compiled stages (Fig. 1). In each stage it reduces the number of pair-sized arrays held in GPU memory at once: it updates the pair representation in blocks, keeps it in host memory during sampling, denoises samples in small groups and computes the shared diffusion conditioning once. A planner reads the compiler’s memory analysis of each stage and selects block and group sizes that fit the free GPU memory. When the planner predicts that the original AF3 program fits, AlphaFit runs it unchanged. AlphaFit keeps AF3’s command line, file formats, weights, input features and sampling procedure. We show that AlphaFit about doubles the largest input one GPU can fold, reduces inference time relative to unified memory and, on targets for which AF3 reproduces its own chain arrangement, yields closer agreement with matched AF3 predictions than AF3 achieves across seeds. Finally, by measuring GPU memory throughout inference, we show that AlphaFit lowers sampled peak GPU memory by 41–56% for four targets on the A30 and that changing a single stage yields much smaller reductions.

**Figure 1.**
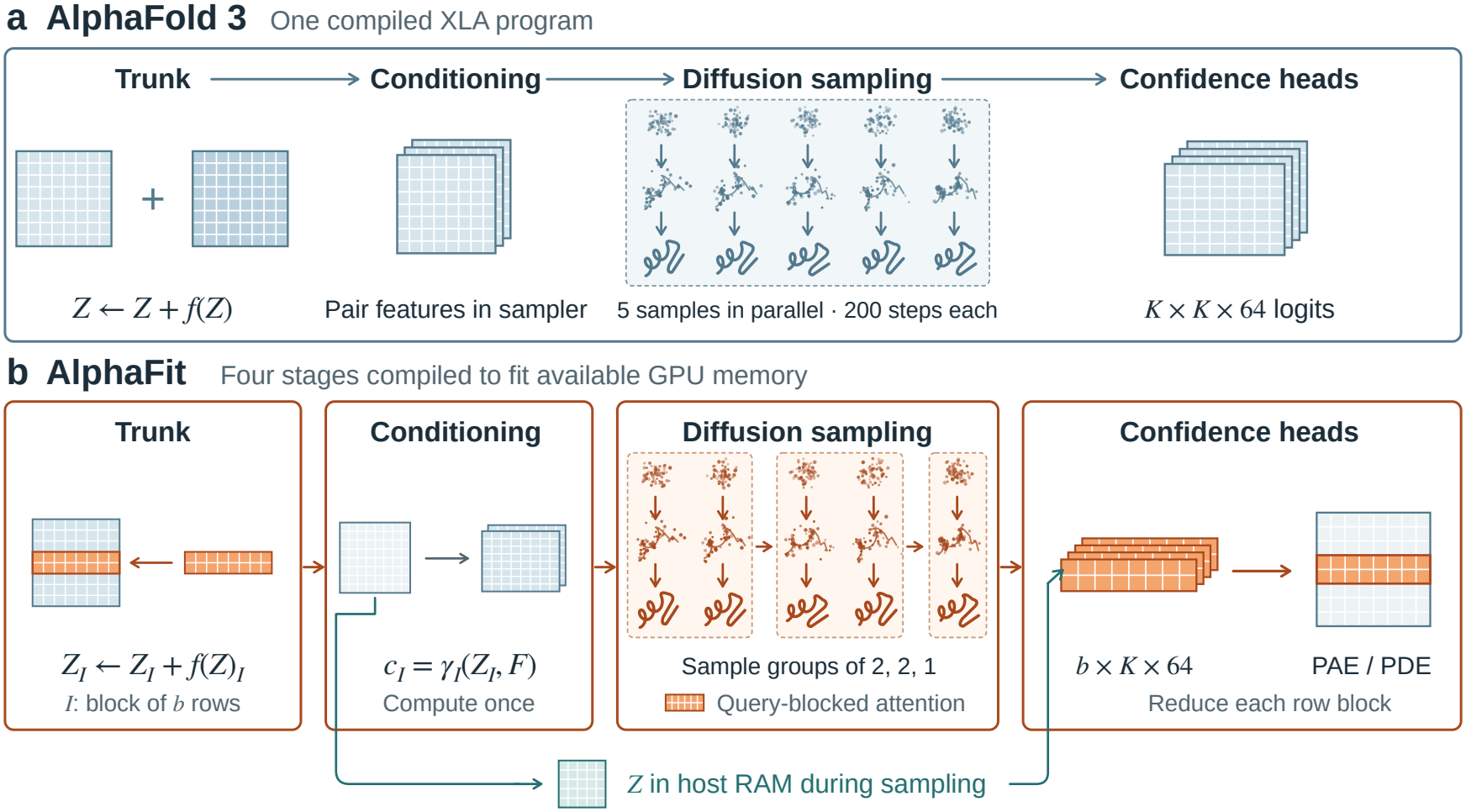
AlphaFit runs AF3 inference as four stages compiled for the available GPU memory. (a) Original AF3 compiles the trunk, diffusion conditioning, diffusion sampling and confidence heads as one XLA program. Each residual step of the trunk, *Z*← *Z* + *f* (*Z*), materializes a full update of the pair representation *Z* (*K*× *K* ×128 for *K* tokens); the static pair features are built inside the sampler; the five diffusion samples are denoised in parallel; and the confidence heads produce *K* ×*K* ×64 logits. (b) AlphaFit compiles each stage as its own program. Trunk: residual updates are written back one row block *I* of *b* rows at a time. Conditioning: the static pair features *c*_*I*_ = *γ*_*I*_ (*Z*_*I*_ , *F*) are computed once from *Z* and the input features *F* , and *Z* is then kept in host memory during sampling. Sampling: the samples are denoised in groups (here 2, 2 and 1) with their original random keys, and attention is computed in query blocks. Confidence heads: *Z* is copied back, and each row block’s *b* ×*K* ×64 logits are reduced to PAE and PDE before the next block. For each stage, the planner selects the largest block size *b* and sample-group size *g* whose XLA memory estimate fits the budget.

## Methods

### AlphaFold 3 inference and its memory

AF3 represents an input padded to *K* tokens (one per standard residue) with a single representation 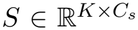 and a pair representation *Z*∈ ℝ^*K×K×C*^ , *C* = 128 (Abramson et al., 2024). Inference has four stages. In the *trunk*, input, MSA and template embeddings initialize *S* and *Z*, which 48 Pairformer blocks refine with recycling; each block updates *Z* by residual steps *Z*← *Z* + *f* (*Z*): outgoing and incoming triangle multiplication, row- and column-wise triangle attention, and a transition applied to each entry. *Diffusion conditioning* combines the trunk outputs and input features *F* into pair and atom-pair features that do not depend on the noise level. In *diffusion sampling*, each of *n*_*s*_ = 5 samples starts from noise and is refined over *T* = 200 steps by a diffusion transformer conditioned on *S* and *Z*. The *confidence heads*, four further Pairformer blocks, read *Z* and each sample’s coordinates and produce predicted lDDT (pLDDT), predicted aligned error (PAE), predicted distance error (PDE) and the ranking scores. One pair-sized array with *β* bytes per element occupies

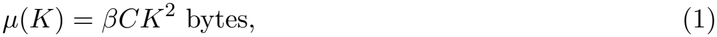

2.25 GiB for a bfloat16 pair (*β* = 2) at 3,072 tokens. Original AF3 compiles all four stages as one XLA program (Bradbury et al., 2018), for which the compiler allocates a single temporary buffer sized for the largest set of simultaneously live intermediates. Several pair-sized arrays can be live at once: the old and new pair of each residual update, triangle-multiplication operands, attention logits of size *H* × *K* × *K* for *H* heads, float32 copies and copies around loops.

### Overview of AlphaFit

AlphaFit compiles the four stages as separate programs, so that each receives its own temporary buffer, and passes the stage outputs between them. Within each stage it reduces the number or size of simultaneously live pair-sized arrays (Supplementary Table 1). Each stage uses a block size *b*, and sampling also uses a group size *g*; the planner chooses them separately for each stage. When the planner’s estimate for the original single program fits, AlphaFit runs that program unchanged. AlphaFit preserves AF3’s random inputs for each sample, even when samples are denoised in sequential groups, and uses AF3’s weights, features, noise schedule and sampling procedure. The rewritten operations compute the same quantities as AF3 in exact arithmetic; in floating point they can change the order of additions. Supplementary Algorithms 1–3 and further details are given in the Supplementary Methods.

### Trunk: block-wise residual updates

Split the token indices into blocks of *b* consecutive rows, *I*_*p*_ ={(*p*− 1)*b* + 1, … , min(*pb, K*)}. A residual step can materialize a full pair update even when *f* is computed in chunks, so AlphaFit writes the residual sum back one block at a time,

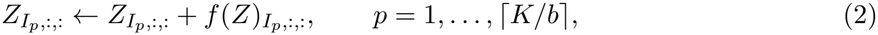

which gives the same update when each block reads only original entries of *Z* or quantities computed before any overwrite. The transition depends on one entry. For row-wise triangle attention, the query, key and value projections use row *i*, and AlphaFit computes the shared pair bias from the normalized pair before overwriting any rows; column-wise attention exchanges the two token axes. The outgoing triangle multiplication *Y*_*ij*_ = ∑_*k*_ *U*_*ik*_ ⊙*V*_*jk*_ mixes row *i* of *U* with all rows of *V* , so AlphaFit builds *V* for all rows first and *U* only for the current block (Algorithm 1). The pair and the cached operand occupy 2*µ*(*K*), and the block operand and output each need *O*(*bKC*). AlphaFit fixes the memory layout of the cached operand so that XLA makes no transposed copy, and inserts optimization barriers that keep XLA from holding extra pair copies at loop boundaries; neither changes any value.

In Algorithm 1, LN is layer normalization, *G* and *W*_*o*_ are the output gate and projection, *σ* is the sigmoid and ⊙ the elementwise product; the incoming direction runs over column blocks. The same row blocks are used in the rest of the trunk. In AF3’s four MSA-stack blocks, AlphaFit adds the outer-product-mean update to the pair one row block at a time and computes the MSA-attention pair logits from row blocks of the normalized pair. Templates are embedded one at a time and summed, as in AF3, with the blocked triangle multiplication. The trunk runs 11 times (10 recycles); AlphaFit keeps the recycled pair in bfloat16 and embeds it in row blocks. The distogram head’s *K* ×*K* ×64 float32 logits are reduced to contact probabilities one row block at a time, and are materialized only when the user requests the distogram. When the whole trunk does not fit as one program, AlphaFit runs each Pairformer sub-step as its own small program that updates the pair in place (layer-by-layer execution), during which the pair waits in host memory while templates are embedded. In a development check on a 3,911-token test complex on the H200, this executor gave trunk outputs (pair and single representations after all recycles) and final models bit-identical to those of the single trunk program.

#### Algorithm 1 Outgoing triangle multiplication in row blocks

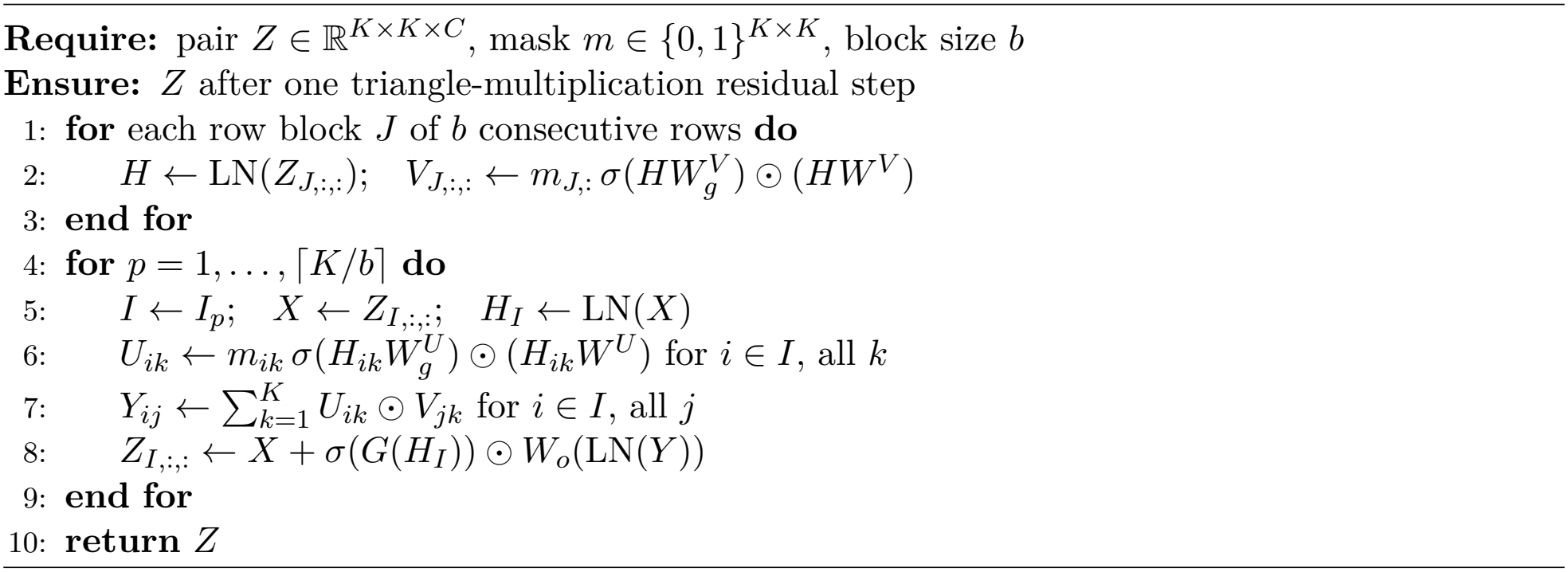

### Conditioning, sampling and confidence heads

#### Conditioning and host-resident pair

Original AF3 computes the static pair conditioning inside the sampling program, where XLA keeps several float32 copies of it. AlphaFit computes it once, in row blocks, in its own program and releases the atom-pair intermediates before denoising. The sampler reads these derived features rather than *Z*, which is needed again only by the confidence heads, so AlphaFit moves *Z* to host memory after conditioning, freeing its GPU buffer, and moves it back before the heads. This lowers GPU memory during sampling by *µ*(*K*), 4.79 GiB at 4,480 tokens, at the cost of two transfers. Where original AF3 carries a float32 copy of the bfloat16 trunk pair, AlphaFit widens only the rows a consumer reads, which represents every stored value exactly.

#### Sample groups and query blocks

AlphaFit draws all initial coordinates and per-sample random keys exactly as AF3 does, then partitions the *n*_*s*_ samples into groups of at most *g* and runs all *T* steps for one group before the next. Each sample’s key is split at every step as in AF3, so grouping preserves each sample’s random inputs while limiting concurrent denoiser activations to *g* samples. Because each attention row depends only on its own query, token attention is computed for *b* queries at a time, *A*_*I*_ = softmax 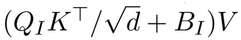, with the pair-bias rows *B*_*I*_ built inside the block.

#### Confidence heads

The four head blocks use the trunk’s block-wise updates. The PDE and PAE heads produce, for every token pair, distributions over 64 bins, which original AF3 materializes as *K* ×*K*× 64 float32 logits. AlphaFit computes them one row block at a time and reduces each block immediately to the expected errors and the TM-score terms used for pTM and ipTM.

### Memory planner

Let *M* be the allocator limit if one is set, or the free GPU memory plus memory held by live arrays. The default budget is *B* = *M* − (0.25 GiB + 0.03*M*). For a compiled program *P* , XLA reports temporary bytes *T* (*P*), output bytes *O*(*P*) and bytes *A*(*P*) shared by inputs and outputs; with *L* the bytes live when *P* runs, the planner estimates

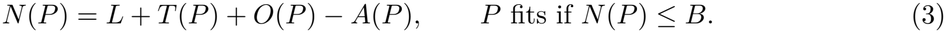

#### Algorithm 2 Choosing a program for one stage

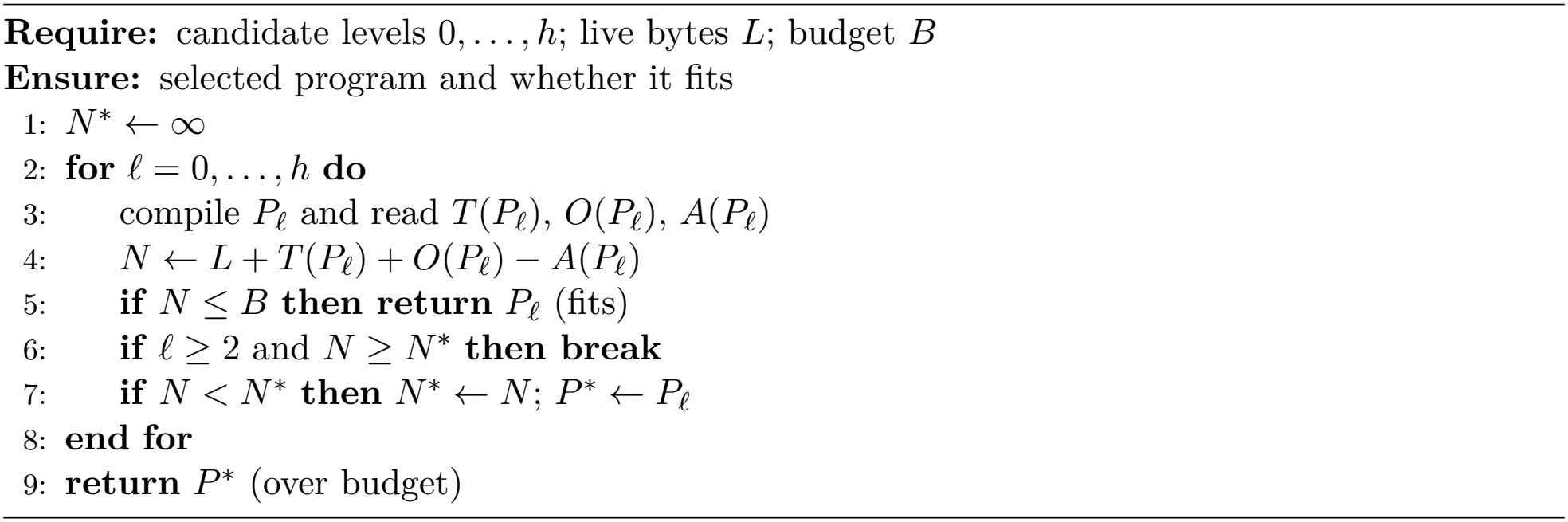

A level *ℓ* ∈ {0, … , 5} sets the block size and the maximum sample-group size,

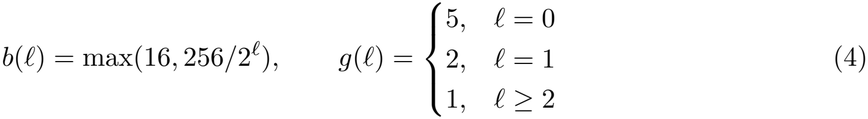

for the default five samples (Supplementary Table 2). Level 0 keeps AF3’s pair-transition and pair-attention chunk settings; higher levels cap them at max(4, 2048*/*2^*ℓ*^) and max(4, 128*/*2^*ℓ*^) rows. The planner first considers the original AF3 program if a size screen (2,500*K*^2^ bytes ≤*B*) permits compilation, and runs it if its estimate fits. Otherwise it compiles each stage at increasing levels and keeps the first that fits (Algorithm 2). It tries the trunk and conditioning as whole programs at levels 0–1 when their size screens (1,024*K*^2^ and 640*K*^2^ bytes) permit, and always tries the confidence heads whole first. Where needed, the trunk and heads switch to layer-by-layer execution, and conditioning streams pair rows from host memory. The search stops early when a level of 2 or more no longer lowers the estimate. If no level fits, the planner reports this and runs the program with the smallest estimate, which may then run out of memory; an estimate above the budget is therefore distinct from an observed out-of-memory failure.

**Table 2.**
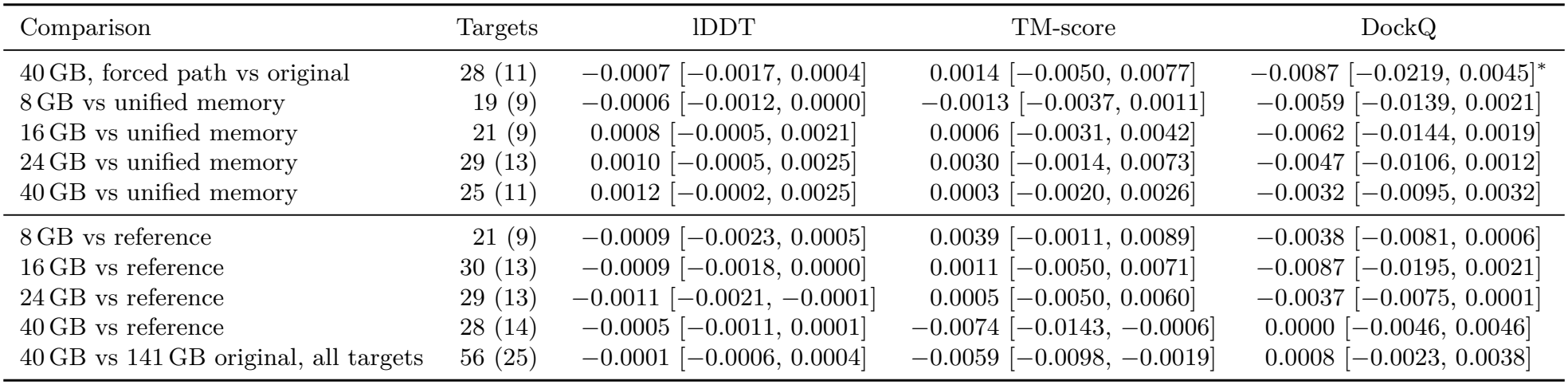
Mean per-target difference from AF3 (AlphaFit minus AF3) in the scores of top-ranked models against the deposited structures, with 90% confidence intervals. The first five rows compare methods on the same GPU: the memory-saving path forced below the original limit of the 40 GB GPU, and AlphaFit against AF3 with unified memory above each budget’s original limit. The next four rows compare AlphaFit above each original limit with original AF3 with the same seeds, run at 40 GB up to 3,072 tokens and at 141 GB above. The last row compares all targets between AlphaFit at 40 GB and original AF3 at 141 GB; for its 28 targets below the 40 GB limit AlphaFit ran the original program, so those form a cross-GPU control. Targets: scored targets (complexes, used for DockQ). The prespecified equivalence margin is ±0.02; the asterisk marks the one interval that crosses it.

#### Implementation and benchmarks

AlphaFit v0.1.0 modifies AF3 at commit `6207434` (19 May 2025; 45 commits after the v3.0.1 tag, package version string 3.0.1; JAX 0.4.34); original AF3 used the same weights and software. Inputs contained the deposited protein chains; MSAs and templates were computed once and reused across runs. Each target used the padded size *K* = 128 ⌈*N/*128 ⌉, except in limit-bracketing runs, which supplied larger sizes for the same target. Times are AF3’s reported per-seed inference times without a compilation cache; they include compilation, for original AF3 in the first seed and for AlphaFit, which plans every seed, in each seed (Supplementary Methods).

##### Capacity benchmark

We drew PDB entries released from 1 January 2023, after AF3’s training cutoff, with 500–7,000 protein residues, at most three distinct entities and 16 chains, and resolution of 3.5 Å or better; additional targets bracketed the limits and extended the length range, giving 46 targets (Supplementary Table 5), six of which exceed 7,000 residues and 26 of which are also in the agreement benchmark. We ran two seeds with five samples each and recorded the largest completed size and the smallest observed out-of-memory failure.

##### Agreement benchmark

A prespecified selection rule, aiming for five single chains and five complexes per size bin, together with prespecified seeds and equivalence margins, gave 31 single proteins and 40 complexes of 2–16 chains (396–6,696 tokens; Supplementary Table 3). On each budget, original AF3 and default AlphaFit ran up to their limits with five shared seeds; on the A100 we also forced the memory-saving path below the original limit. Above each original limit we compared AlphaFit with AF3 using unified memory on the same GPU with the first seed, up to the sizes expected to finish within about 20 h per seed, estimated from the capacity benchmark; a run that exhausted GPU memory, host memory or time ended the unified-memory series on that GPU for inputs of the same or larger size. Original AF3 also ran on the H200 with the shared and five further seeds, as the reference above the A100 limit and as a seed-to-seed control. The agreement analyses retained only complexes whose chain arrangement original AF3 itself reproduced across its own runs (25 of 40; Supplementary Note 8).

##### Hardware

We used NVIDIA A30 (24 GB), A100 (40 GB) and H200 (141 GB) GPUs. All measured 8 and 16 GB results except the planner example for 8K97 used memory caps on an A30, which keep its compute and bandwidth. Unified memory used AF3’s documented settings (Google DeepMind, 2024): `TF_FORCE_UNIFIED_MEMORY=true`, `XLA_PYTHON_CLIENT_PREALLOCATE=false`, `XLA_CLIENT_MEM_FRACTION=3.2` (scaled by the cap divided by the device memory for capped budgets) and the pair-transition shard specification ((2048, None), (3072, 1024), (None, 512)). With these settings original AF3 wrote byte-identical model files with and without unified memory on the H200 (3 targets, 15 models). Budgets are named in GB and memory is reported in GiB.

##### Memory profiling

AF3 by default preallocates 95% of GPU memory, so the memory in use does not show what inference needs. For the memory curves we therefore allocated GPU memory on demand and returned it when freed (`XLA_PYTHON_CLIENT_PREALLOCATE=false`, `XLA_PYTHON_CLIENT_ALLOCATOR=platform`), ran one seed with five samples on the 24 GB A30, sampled memory with `nvidia-smi` every 200 ms and timestamped AlphaFit’s stage boundaries in its log. Each target ran with original AF3, with the original code compiled as separate stage programs, with AlphaFit’s code in one stage at a time and in all four stages; because these targets fit original AF3, the memory-saving path was forced and held at level 0 (256-row blocks, five samples together; Supplementary Note 1). Peaks include the CUDA context and model parameters. For the memory inside the compiled programs, we read XLA’s buffer assignment and execution schedule and computed the bytes occupied by live intermediate buffers at each position, counting buffers that share memory once.

##### Scoring and statistics

The top-ranked of five samples per seed was scored against the deposited structure with OpenStructure (Biasini et al., 2013): lDDT (Mariani et al., 2013), TM-score from US-align (Zhang et al., 2022) and interface DockQ for complexes (Basu and Wallner, 2016). Model-to-model TM-scores compared models with the same seed and sample index; copies of identical chains were first mapped to one another by the assignment that minimizes the C*α* RMSD after superposition. Equivalence used two one-sided *t*-tests on per-target mean differences (AlphaFit minus AF3) at *α* = 0.05 (Schuirmann, 1987), with prespecified margins of ±0.02 for lDDT, TM-score and DockQ. For the coverage analysis, a pair of distinct reviewed human proteins from UniProtKB/Swiss-Prot (The UniProt Consortium, 2023) fell within a limit when its combined length was at most that limit; intervals used 1,000 bootstrap resamples of proteins.

## Results

### AlphaFit increases the input size AF3 can fold on one GPU

We measured the largest input that completed under budgets of 8, 16, 24, 40 and 141 GB with unified memory disabled (Table 1, Fig. 2a). To bracket each limit we also ran targets padded above their own size; for example, the 8 GB limit was set with 8EKT (2,760 tokens) padded to 2,944 and 3,072 tokens, and the 141 GB limit with 8HR9 (13,258 tokens) padded to 14,848 and 15,360 (Supplementary Table 6). AlphaFit increased the largest completed input from 1,152 to 2,944 padded tokens at 8 GB (2.6-fold), from 2,048 to 4,736 at 16 GB, from 2,560 to 5,376 at 24 GB, from 3,072 to 7,424 at 40 GB and from 7,168 to 14,848 at 141 GB. At 15,360 tokens on the H200, AlphaFit ran out of memory in the template embedding at the start of the trunk, whose memory its block sizes barely reduce.

**Figure 2.**
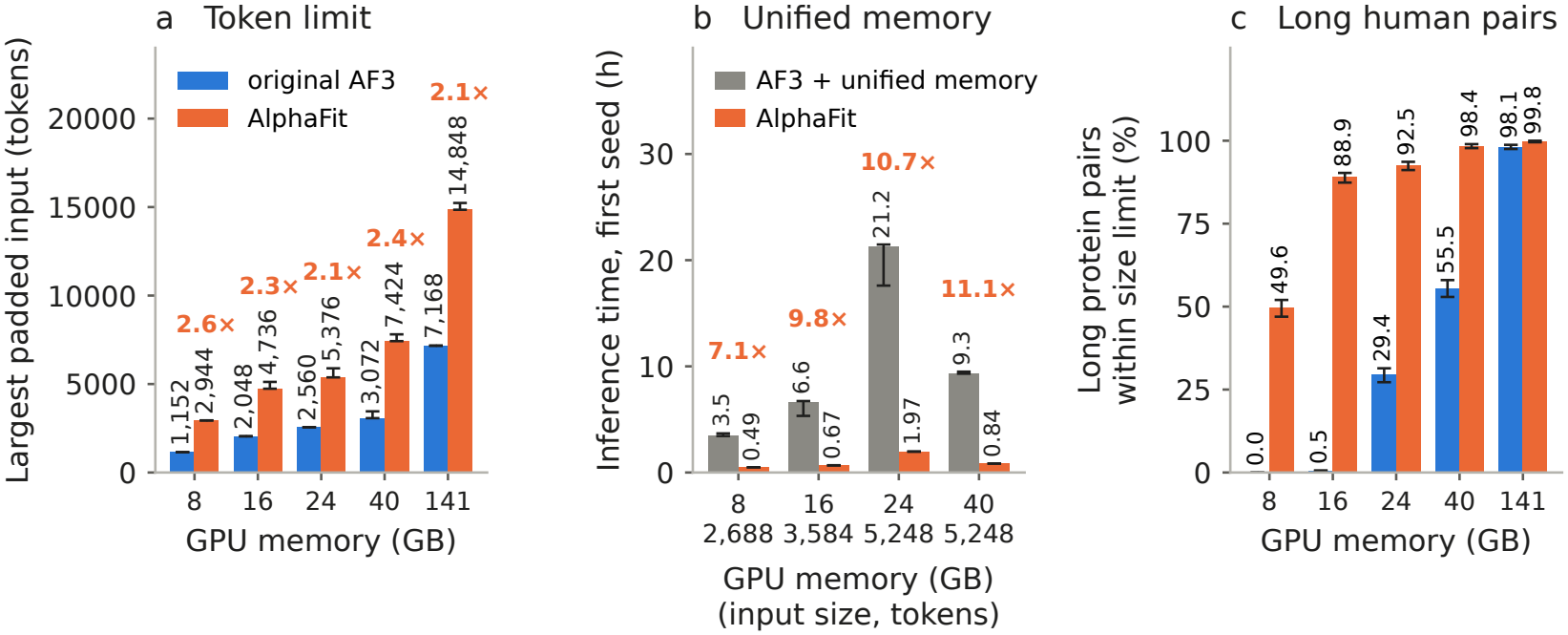
AlphaFit raises the input limit of one GPU and is faster than unified memory. (a) Largest padded input that completed without unified memory, for original AF3 (blue) and AlphaFit (orange). Whiskers extend to the size just below the first observed out-of-memory failure; numbers give the ratio of the limits. (b) Inference time for the first seed (five samples) at the largest padded size completed by both AF3 with unified memory and AlphaFit on each budget (input size below each budget). Bars give the median over the targets of that size (3, 3, 5 and 5 targets), whiskers the range, and numbers the median ratio of unified-memory to AlphaFit time. (c) Fraction of pairs of reviewed human proteins of at least 1,000 residues each (2,409 proteins) whose combined length is within the limit in (a), with 95% bootstrap intervals.

To relate these limits to biological inputs, we counted pairs of reviewed human proteins whose combined length fell within each limit. Of all pairs among 20,429 reviewed human proteins, 44.0% have a combined length of at least 1,000 residues. For pairs of the 2,409 proteins of at least 1,000 residues each, AlphaFit raised the fraction within the limit from 0% to 49.6% at 8 GB, from 0.5% to 88.9% at 16 GB, from 29.4% to 92.5% at 24 GB and from 55.5% to 98.4% at 40 GB (Fig. 2c); original AF3 exceeded 90% only on the H200 (98.1%). Over all pairs, the fraction rose from 65.8% to 97.0% at 8 GB (Supplementary Fig. 1, Supplementary Table 7). These are all combinations of two proteins, not known interactions, and they count input length only.

The planner reaches these limits by shrinking blocks and sample groups only as far as each stage needs. For 8K97 (4,480 tokens) on an A100 capped at 16 GB, XLA’s estimate of the sampler’s temporary storage fell from 6.13 to 3.07 to 1.42 GiB as the block and group sizes fell from 256 rows and five samples to 128 and two and then to 64 and one. Live arrays occupied 12.10 GiB at all three levels, so the total estimate fell from 18.23 to 15.18 to 13.53 GiB, and the last configuration fitted the 14.48 GiB budget. Near the limits the planner used levels 3–5, with small blocks and one sample at a time, so capacity there is gained at the cost of time.

### AlphaFit is faster than unified memory

Unified memory also lets AF3 run inputs above its GPU-only limit, so we compared the two on the same GPU for the 115 target–budget pairs above the original limits that both completed (first seed, five samples). AlphaFit completed all 134 eligible pairs; as prespecified, unified memory was run only up to the sizes expected to finish within about 20 h per seed (Supplementary Table 8). The median ratio of unified-memory to AlphaFit time was 4.0 at 8 GB (23 inputs), 2.3 at 16 GB (27), 5.3 at 24 GB (36) and 1.6 at 40 GB (29), ranging from 0.9 to 11.3 and generally increasing with input size (Supplementary Fig. 2). Unified memory was competitive only just above the original limit (ratios 0.9–1.4), where little data must be paged. At the largest size both completed, unified memory took 7.1, 9.8, 10.7 and 11.1 times as long as AlphaFit at 8, 16, 24 and 40 GB; at 40 GB, for example, 9.3 h compared with 0.84 h for 5,248-token inputs (Fig. 2b). At 8 GB, unified memory ran out of memory for the 2,816-token input 8RFG, which AlphaFit completed: with AF3’s documented settings, unified memory can address 3.2 times the GPU memory.

The capacity benchmark showed the same pattern. On the A100, unified memory took 21.7 h for two seeds of the 5,327-residue complex 9NV1, and inputs of 6,144 and 6,656 tokens did not complete their first seed within 24 h, whereas AlphaFit completed two seeds in 2.6 and 3.4 h. On the H200, inputs of 7,424–8,064 tokens, just above the original limit, gave ratios of 0.95–1.23, and the 10,880-token input 8JFL exceeded the 320 GB host-memory allocation of its job after 15.2 h with unified memory.

Below the original limit, AlphaFit runs the original program when the planner predicts it will fit. To measure the cost of the memory-saving path itself, we forced it on all 37 targets that fit original AF3 on the A100: it took a median 14% longer per seed, partly from compiling every seed (interquartile range 8–38%; Supplementary Table 9). The cost lies mainly in sampling, which took 30% longer at level 0 and 3.7 times as long with one sample at a time (level 2) for a 2,816-token input, whereas the trunk took about as long as with original code. In the memory-profiling runs on the A30, level-0 AlphaFit inference times were within 5% of those of original AF3 for four inputs of 1,536–2,560 tokens.

### Matched-seed AlphaFit predictions agree closely with AF3’s

We next asked how closely AlphaFit reproduces AF3, using the prespecified benchmark of 71 targets released after AF3’s training cutoff. For inputs that fit original AF3, default AlphaFit produced byte-identical model coordinates, confidence files and ranking files in 103 of 105 target–GPU combinations (2,575 of 2,625 models; Supplementary Table 10). In the two exceptions, 2,048-token complexes at 16 GB, the estimate for the original program (14.88 GiB) slightly exceeded the usable budget (14.73 GiB), so AlphaFit chose the memory-saving path.

Above the original limits we compared AlphaFit with AF3 using unified memory on the same GPU, with the same features and seeds, for 46 targets in 94 target–GPU comparisons (Supplementary Note 8). Matched predictions were close in structure: the median TM-score between AlphaFit and AF3 models paired by seed and sample was 0.993–0.999 across the four budgets, whereas the medians between matched samples of two AF3 seeds (on the A100 up to 3,072 tokens and on the H200 above) were 0.891–0.951; pooling all 470 model pairs gave 0.996 and 0.912. For different samples of one AF3 seed, the medians were 0.907–0.955 (Fig. 3c). Scores of the top-ranked models against the deposited structures were close at every budget (Fig. 3b), with squared correlations between AlphaFit and AF3 of 0.997–1.000 for lDDT, 0.998–0.999 for TM-score and 0.997–0.999 for DockQ at each budget, and 0.943–0.999 for AF3’s ranking score; pooling all comparisons at 40 GB, including the memory-saving path forced below the original limit, gave higher squared correlations than between two seeds of original AF3 for lDDT and TM-score and similar ones for mean pLDDT and DockQ (Supplementary Fig. 3). TM-scores below 0.9 occurred in 9–19% of matched AlphaFit– AF3 model pairs and in 39–53% of AF3 seed-to-seed pairs. For the 8BY8 homodimer, AlphaFit with 8 GB and AF3 on the H200 gave models 0.18 Å apart (C*α* RMSD), with lDDT 0.906 and 0.904 (Fig. 3a).

**Figure 3.**
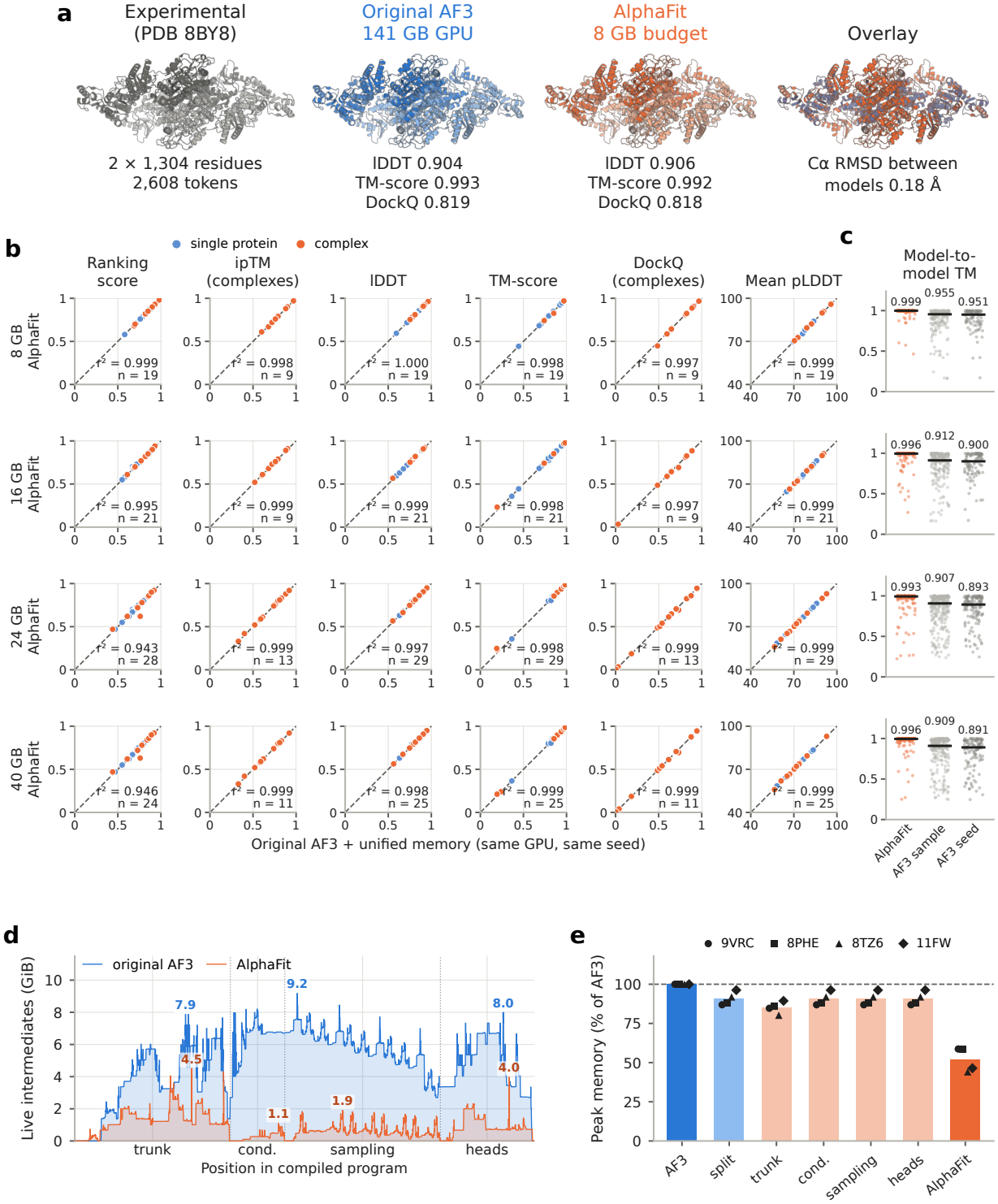
AlphaFit’s predictions agree closely with AF3’s, and its restructured stages lower peak memory. (a) Experimental structure of the 8BY8 homodimer and models from original AF3 on the 141 GB H200 and from AlphaFit with an 8 GB budget, with their superposition. (b) AF3 confidence scores and scores against the deposited structures of the top-ranked models of AlphaFit (y axis) and original AF3 with unified memory (x axis), on the same GPU with the same seed, for inputs above each budget’s original limit (one point per target; blue, single proteins; orange, complexes). Rows give the budget: 8 and 16 GB budgets set on an A30, the 24 GB A30 and the 40 GB A100. ipTM and DockQ include complexes only, and predictions with AF3’s clash penalty are not shown for the ranking score. The dashed diagonal marks equal scores; *r*^2^, squared Pearson correlation; *n*, targets. (c) TM-score between matched models at each budget: AlphaFit against AF3 with unified memory with the same seed and sample index (AlphaFit; 95, 105, 145 and 125 pairs at 8, 16, 24 and 40 GB); original AF3 against another sample of the same seed (AF3 sample; 190, 210, 290 and 250 pairs); and original AF3 against another seed for the same targets (AF3 seed; 95, 105, 145 and 125 pairs). Black lines and numbers give medians. (d) Memory occupied by live intermediate arrays inside the compiled programs for 8PHE (1,664 tokens) on the 24 GB A30, reconstructed from XLA’s buffer assignment, for original AF3 (one program, blue) and AlphaFit (four programs, orange). The x axis is the position in each program’s execution order, not time; loops appear once, so sampling shows one loop iteration (four denoising steps), and original AF3 computes the conditioning (cond.) within every step. Numbers give the peak in each stage. Model parameters and program inputs and outputs are not included, so heights are not comparable with (e). (e) Peak GPU memory, sampled every 200 ms on the 24 GB A30, as a percentage of original AF3’s, for 9VRC (1,536 tokens), 8PHE (1,664), 8TZ6 (2,176) and 11FW (2,560): original AF3; the original code compiled as separate stage programs (split); AlphaFit’s code in one stage only (trunk, cond., sampling or heads); and AlphaFit’s code in all four stages. Bars give the mean over targets and symbols the individual targets.

Mean differences in top-ranked model scores were equivalent within the prespecified margins of ±0.02 in 29 of 30 tests: the 90% confidence intervals lay within the margins for lDDT, TM-score and DockQ for AlphaFit against AF3 with unified memory on the same GPU at each budget and for AlphaFit above each original limit against original AF3 on a 40 or 141 GB GPU, and for lDDT and TM-score on the memory-saving path forced below the original limit; for DockQ on that path the lower bound of the interval was −0.022, just outside the margin, because for one seed of the retained complex 8PMI AlphaFit and AF3 predicted different chain arrangements (Table 2, Supplementary Table 11, Supplementary Note 8). The comparisons share targets, so they are not independent. Mean differences were at most 0.0012 in magnitude for lDDT, 0.0074 for TM-score and 0.0087 for DockQ. For the 28 targets above the 40 GB limit, AlphaFit at 40 GB and original AF3 at 141 GB differed by −0.0005 in mean lDDT, −0.0074 in TM-score and 0.0000 in DockQ. For mean pLDDT, pTM and ipTM all intervals lay within their margins (Supplementary Table 12). Comparisons across GPUs include architecture differences: for the 28 targets that fit both GPUs, original AF3 with the same seeds on the 40 and 141 GB GPUs differed by 0.0003, −0.0043 and 0.0018, similar to AlphaFit’s differences (Supplementary Table 13); this control cannot separate the hardware effect for the larger targets, which fit only the 141 GB GPU.

To find where the remaining differences arise, we switched AlphaFit’s code on for one stage at a time, with the other stages on original code, for four targets below the original limit (896– 2,816 tokens; 25 predictions per configuration; Supplementary Note 2, Supplementary Table 15). The trunk accounted for almost all coordinate differences: its block-wise operations change the order of floating-point additions, and the trunk output conditions every denoising step, so small rounding differences can grow during sampling. Running both codes in float32 rather than bfloat16 supported this explanation: for three of these targets (896–1,664 tokens), the relative difference in the trunk pair representation fell from 3.7–5.7% to 0.06–0.64%, the largest C*α* RMSD between matched samples fell from 0.49–10.5 Å to 0.009–0.24 Å, and the top-ranked sample was the same for all three targets (Supplementary Note 2, Supplementary Table 16). With only the trunk changed, the median C*α* RMSD from AF3 was 0.53 Å, the same as with all four stages changed, although one model of the single chain 9Y92 differed by 10.5 Å, per-atom pLDDT changed by up to 15.2 and the top-ranked sample changed in 2 of 5 target–seed pairs. Conditioning alone and sampling alone at level 2 (64-row blocks, one sample at a time) changed coordinates by at most 0.046 and 0.035 Å, yet changed the top-ranked sample in 1 and 2 of 5 target–seed pairs, respectively, where samples had similar ranking scores; sampling at level 0 reproduced the original coordinates, confidences and ranking in all 25 comparisons. Changing only the confidence heads preserved all coordinates and the top-ranked samples but changed confidence values slightly.

### Several stages contribute to peak memory

We sampled GPU memory every 200 ms on the A30 during inference of four targets of 1,536–2,560 tokens, with memory allocated on demand (Supplementary Note 4). Original AF3 rose at the start of inference to a plateau held until the end; for 11FW at 2,560 tokens, near the A30’s original limit, this plateau was 20.6 GiB, and AlphaFit’s peak was 9.6 GiB (Supplementary Fig. 4). Across the four targets AlphaFit lowered peak memory by 41–56%, with inference times within 5% of original AF3 (Supplementary Table 17). XLA’s buffer assignment for 8PHE (1,664 tokens) explains this (Fig. 3d, Supplementary Fig. 5): in the single original program, live intermediates peaked at 7.9 GiB in the trunk, 9.2 GiB during conditioning and sampling and 8.0 GiB in the heads, within one 9.6 GiB workspace, whereas AlphaFit’s four programs needed workspaces of 4.5, 1.2, 2.3 and 4.0 GiB.

Because the three parts need similar memory with original code, reducing one stage alone helps little (Fig. 3e). Compiling the original code as separate stage programs lowered the peak by 4–13%; adding AlphaFit’s code to any single stage lowered it by at most a further 12 percentage points, for the trunk, and left it unchanged for the other stages, because another stage still set it. With all four stages changed, the peaks were 44–59% of AF3’s. XLA’s estimates show the same balance at larger sizes: for 8PHE padded to 4,096 tokens, the original trunk, combined conditioning and sampling, and heads required 47.2, 40.8 and 38.7 GiB, which AlphaFit’s settings reduced to 10.1, 11.2 and 9.3 GiB (Supplementary Fig. 6, Supplementary Table 18). Estimated from fitted stage-memory curves, keeping any one of the trunk, heads or sampling on original code held the 8 GB limit at 1,536 tokens or fewer, compared with 2,944 with all four stages restructured (Supplementary Note 5, Supplementary Table 19).

## Discussion

AlphaFit about doubled the largest input that one GPU can fold across the budgets tested, with the largest relative gain at 8 GB. AlphaFit and unified memory both let AF3 run inputs above the GPU-only limit, but they move data differently: unified memory pages data on demand, and its cost grows as the working set exceeds GPU memory, whereas AlphaFit shrinks the working set so that it fits and moves the trunk pair to the host and back once. AlphaFit was therefore faster for 107 of the 115 inputs above the original limits, by a factor that grew with input size (median 2.8, up to 11.3); just above the original limit, where little data must be paged, unified memory was about as fast. Tight budgets still cost time, because the planner then denoises samples in smaller groups.

Other memory-saving methods, some with similar strategies, target training, several GPUs or other models, so their input limits are not directly comparable with AlphaFit’s (Supplementary Table 20). We therefore used the official AF3, with and without unified memory, as the baseline.

AlphaFit’s predictions agreed with AF3’s more closely than AF3’s own predictions agree across random seeds or samples, and the mean differences in lDDT, TM-score and DockQ met the prespecified equivalence margins in all but one test. The largest individual differences arose where a small change in confidence selected a different top-ranked sample, and in one retained complex, 8PMI, AlphaFit and AF3 predicted different chain arrangements for one seed (Supplementary Note 8). The per-stage experiments locate the remaining differences in the trunk, where block-wise updates change the order of floating-point operations; the sampling and conditioning changes moved coordinates by at most 0.05 Å, although they changed per-atom confidences by up to 1.2 and, where samples had similar ranking scores, which sample ranked first. Matched random draws therefore give closely matching, not identical, predictions above the original limit. Below it, AlphaFit runs the original program when the planner predicts it fits, and its output was byte-identical to AF3’s in 103 of 105 target–GPU combinations; the two exceptions lay at the edge of the 16 GB budget, where the planner chose the memory-saving path.

AlphaFit extends AF3 across the whole range of GPU memory we tested, from workstation cards to the largest data-centre GPUs. With 8–16 GB, the memory of many workstation and laptop GPUs, original AF3 could fold almost no pair of long human proteins, whereas with AlphaFit 49.6% and 88.9% of these pairs fell within the limits; unified memory took 7.1 times as long at 8 GB for the largest inputs both completed. Our 8 and 16 GB budgets were caps on a data-centre GPU, which reproduce the memory limit but not the lower compute of consumer cards, so runtimes on such cards will be longer. On large GPUs, AlphaFit folds inputs beyond the capacity observed for original AF3: on the 141 GB GPU, up to 14,848 tokens against 7,168, and on a 40 GB GPU an input of 7,424 tokens, larger than the padded size of 7,296 tokens at which original AF3 ran out of memory with 141 GB. Unified memory extended original AF3 on the 141 GB GPU only slightly: the 10,880-token input 8JFL exceeded its job’s 320 GB host-memory allocation after 15.2 h. At these sizes our runs show that inference completes; how accurately AF3 itself predicts such large assemblies remains to be assessed.

Our study has limitations. Inputs were protein chains only; ligands, nucleic acids, ions and modified residues were not tested. Agreement and accuracy were assessed on targets of up to 6,301 tokens (8UB4, padded to 6,400), so the larger examples show that inference completes, not that it is accurate. Keeping the trunk pair in host memory needs about 2*CK*^2^ bytes of host memory (52.6 GiB at 14,848 tokens), and at 15,360 tokens on the H200 the template embedding set the limit. We tested one AF3 snapshot; later releases were not tested. AlphaFit extends single-GPU AF3 inference to longer proteins and larger complexes with the original weights and sampling procedure, without changing how users run AF3 or tuning for each GPU.

## Author contributions

M.H. designed and implemented AlphaFit, ran the benchmarks, analysed the data and wrote the manuscript. K.Z. conceived and supervised the project and revised the manuscript. Both authors approved the final version.

## Use of AI tools

The authors used Anthropic’s Claude Opus 5.5 to assist with debugging the AlphaFit code, automating benchmark runs on the high-performance computing cluster, writing plotting code for the benchmark figures, and checking the grammar of the manuscript. The authors reviewed the AI-assisted work, edited the manuscript, and take full responsibility for the code, reported results, and final manuscript.

## Supplementary data

Supplementary data are available with this preprint.

## Data availability

The experimental structures are available from the Protein Data Bank. The AlphaFit code, analysis plan, target lists and random seeds are available at https://github.com/hemmati-mo/AlphaFit.

