## Supplementary Information for "AlphaFit: Memory-efficient AlphaFold 3 for long proteins and complexes on small GPUs"

*Corresponding author: Kourosh Zarringhalam, Kourosh.Zarringhalam@umb.edu


#### Contents


- Supplementary Methods (including Supplementary Algorithms 1–3)
- Supplementary Notes 1–8
- Supplementary Figures 1–6
- Supplementary Tables 1–20


#### Supplementary Methods

This section gives the details of AlphaFit’s memory-saving path and of the benchmarks that the main text summarizes. Algorithm 1 (outgoing triangle multiplication in row blocks) and Algorithm 2 (the planner’s choice of a program for each stage) are in the main text; Supplementary Algorithms 1–3 are given here.

##### AlphaFold 3 inference

AF3 represents an input padded to $K$ tokens (one token per standard residue) with a single representation $S \in \mathbb{R}^{K \times C_s}$ and a pair representation $Z \in \mathbb{R}^{K \times K \times C}$, $C = 128$. In the Pairformer and the diffusion transformer, the pair representation also biases attention. For one head, a learned projection of the normalized pair features gives a bias $B_{ij}$ for query $i$ and key $j$, combined with scaled query–key products and a padding mask $M$:

$$B_{ij} = w^\top \mathrm{LN}(Z_{ij}), \qquad A = \mathrm{softmax}_j \left( \frac{QK^\top}{\sqrt{d}} + B + M \right) V,$$

where $d$ is the query and key dimension and LN denotes layer normalization. For row-wise triangle attention, the context for one head is $\sum_k \alpha_{ijk} v_{ik}$ with $\alpha_{ijk} = \mathrm{softmax}_k(q_{ij}^\top k_{ik}/\sqrt{d} + \beta_{jk} + m_{ik})$; the query, key and value projections use row $i$, and AlphaFit computes the shared bias $\beta_{jk}$ from the normalized pair before overwriting any rows of $Z$. Column-wise attention exchanges the two token axes.

##### Trunk: MSA stack, templates, recycling and distogram

Each trunk iteration first embeds the templates and runs AF3’s four MSA-stack blocks, which also update the pair. In the MSA stack, AlphaFit adds the outer-product-mean update into the pair one row block at a time, computes the MSA-attention pair logits from row blocks of the normalized pair, and uses the blocked triangle multiplication of main-text Algorithm 1. The template embedding processes one template at a time and sums the results, as AF3 does, with the same blocked triangle multiplication in its pair stack; in layer-by-layer execution the trunk pair waits in host memory while the templates are embedded. AF3 runs the trunk 11 times (10 recycles), each time embedding the previous iteration’s pair and single representations; AlphaFit keeps the recycled pair in bfloat16, builds its embedding in row blocks and, in layer-by-layer execution, runs each recycle as a sequence of small programs. The distogram head returns only contact probabilities by default; AlphaFit computes its $K \times K \times 64$ float32 logits one row block at a time and reduces each block to contact probabilities, and computes the full logits, as AF3 does, only when the user requests the distogram output.

*Layer-by-layer execution.* When the whole trunk does not fit as one program, AlphaFit runs each Pairformer sub-step (two triangle multiplications, two triangle attentions and the transition) as its own small compiled program that updates the pair in place, with the layer's weights passed as arguments. The peak is then that of the largest sub-step. This executor runs the same module code and gave a trunk output bit-identical to the single trunk program.

#### Diffusion conditioning

The denoiser uses static pair features, which depend only on the trunk outputs and input features, and single-token conditioning, which depends on the noise level. Original AF3 computes the static pair conditioning inside the sampling program, where XLA keeps several float32 copies of it. AlphaFit computes it once in its own program (Supplementary Algorithm 1). For each row block $I$, it combines $Z_{I,:,:}$ with relative-position features to give the transformer pair features and an atom-conditioning projection, $c_I = \gamma_I(Z_{I,:,:}, F)$. It then combines the atom projection with $S$ and the input atom features to compute the pair biases $\lambda$ of the atom-attention encoder and decoder. The sampler reuses these features for all 200 steps and all samples, and the atom-pair intermediates are released before denoising. The trunk computes $Z$ in bfloat16; where original AF3 carries a float32 copy, AlphaFit keeps the bfloat16 values and widens only the rows a consumer reads, which represents every stored value exactly.

*Host-resident pair.* Let $\mathcal{D}_s$ be the set of arrays that stage $s$ reads. The trunk pair satisfies $Z \in \mathcal{D}_{\text{cond}}$, $Z \notin \mathcal{D}_{\text{sample}}$ and $Z \in \mathcal{D}_{\text{heads}}$, because the sampler reads the derived pair features rather than $Z$ itself. AlphaFit therefore copies $Z$ to host memory after conditioning, frees it on the GPU, and copies it back before the confidence heads. This lowers GPU memory during sampling by $\mu(K)$, for example 4.79 GiB at 4,480 tokens, at the cost of two transfers of $\mu(K)$ bytes. When conditioning does not fit as one program, $Z$ is moved to the host first and conditioning reads it in row blocks.

**Supplementary Algorithm 1** Diffusion conditioning with a host-resident pair

**Require:** trunk outputs $S$, $Z$; input features $F$; block size $b$<br>
**Ensure:** transformer pair features $c$, atom-pair biases $\lambda$; host copy of $Z$<br>
**for** each row block $I$ **do**<br>
$\quad c_I \leftarrow \gamma_I(Z_{I,:,:}, F)$ $\quad \triangleright$ relative-position features added; bfloat16 rows widened to float32<br>
**end for**<br>
$\lambda \leftarrow$ atom-attention pair biases from the atom projection of $c$, $S$ and $F$<br>
release the atom-pair intermediates<br>
copy $Z$ to host memory; free its GPU buffer<br>
**return** $c$, $\lambda$

#### Diffusion sampling

*Sample groups.* AF3 draws all initial coordinates from one random key and uses a separate key to initialize the per-sample random streams, then denoises all $n_s = 5$ samples together. AlphaFit draws the same initial coordinates and keys before partitioning the samples into groups,

$$\{1, \ldots, n_s\} = G_1 \cup \cdots \cup G_{\lceil n_s/g \rceil}, \qquad |G_r| \leq g,$$

and runs all $T$ steps for one group before starting the next (Supplementary Algorithm 2). At each step each sample's key is split into the next carried key and separate keys for noise and coordinate augmentation, as in AF3. Grouping therefore preserves each sample's random inputs and noise schedule while limiting concurrent denoiser activations to $g$ samples. The final coordinates are concatenated in the original sample order.

*Query-blocked attention.* Each row of $\text{softmax}(QK^\top/\sqrt{d} + B)V$ depends only on its own query, so the token-level attention of the diffusion transformer is computed for one block of $b$ queries at a time, $A_I = \text{softmax}(Q_I K^\top/\sqrt{d} + B_I)V$, with the pair-bias rows $B_I$ computed inside the block. This avoids materializing the $H \times K \times K$ logits and the pair-bias tensor.

**Supplementary Algorithm 2** Diffusion sampling in sample groups

**Require:** $S$, conditioning $c$ and $\lambda$, sampler key $k$, group size $g$, block size $b$
**Ensure:** coordinates of $n_s$ samples
$(k_s, k_x) \leftarrow \text{split}(k, 2)$
draw all initial coordinates $x_1^{(0)}, \ldots, x_{n_s}^{(0)}$ with $k_x$ at the initial noise level
$(k_1, \ldots, k_{n_s}) \leftarrow \text{split}(k_s, n_s)$
**for** each consecutive group $G_r$ of at most $g$ samples **do**
  **for** $t = 1, \ldots, T$ **do**
    for each $n \in G_r$: $(k_n, k_n^{\text{noise}}, k_n^{\text{aug}}) \leftarrow \text{split}(k_n, 3)$
    $x_n^{(t)} \leftarrow \Phi_t(x_n^{(t-1)}; S, c, \lambda, k_n^{\text{noise}}, k_n^{\text{aug}})$, attention in query blocks of $b$
  **end for**
**end for**
**return** $(x_1^{(T)}, \ldots, x_{n_s}^{(T)})$ in the original order; release $c$ and $\lambda$

#### Confidence heads

AlphaFit copies $Z$ back to the GPU and, for each sample, adds AF3's embedding of the predicted coordinates to the pair. The four confidence Pairformer blocks then run with the same block-wise residual updates as the trunk, or layer by layer when needed. The output heads produce, for every token pair, distributions over 64 distance-error bins for PDE and PAE, which original AF3 materializes as $K \times K \times 64$ float32 logits and probabilities. AlphaFit computes them one row block at a time and reduces each block immediately to the expected errors and the TM-score terms used for pTM and ipTM (Supplementary Algorithm 3). The PDE logits are symmetrized, so each block computes the half logits for its rows and for the corresponding columns. Single-token outputs (predicted lDDT and the resolved and clash terms) are computed as in AF3.

**Supplementary Algorithm 3** Confidence heads in row blocks

**Require:** host copy of $Z$; $S$; sample coordinates $x_n$; block size $b$
**Ensure:** pLDDT, PAE, PDE and pTM/ipTM terms for each sample
copy $Z$ to the GPU
**for** each sample $n$ **do**
  $P \leftarrow Z + E(x_n, S, F)$ $\triangleright$ embedding of predicted distances, in row blocks
  apply four Pairformer blocks to $(P, S)$ with block-wise residual updates
  **for** each row block $I$ **do**
    $\ell_I^{\text{PDE}} \leftarrow h(P_{I,:}) + h(P_{:,I})^\top$; $\ell_I^{\text{PAE}} \leftarrow W_{\text{PAE}} \, \text{LN}(P_{I,:})$
    $\text{PDE}_I, \text{PAE}_I \leftarrow$ expected bin centres under $\text{softmax}(\ell_I)$
    accumulate the TM-score terms of rows $I$ from $\text{softmax}(\ell_I^{\text{PAE}})$
  **end for**
  pLDDT and other single-token outputs from $S$ and $P$, as in AF3
**end for**

#### Memory planner

The planner's budget, memory estimate, levels and search (Algorithm 2) are described in the main-text Methods; Supplementary Table 2 lists the block and sample-group sizes of each level.

#### Implementation

AlphaFit v0.1.0 modifies the AF3 code at commit `6207434` (19 May 2025; 45 commits after the v3.0.1 release, version string 3.0.1; JAX 0.4.34); later releases (v3.0.2–v3.0.5) were not tested. Original AF3 used the same weights and software versions. A per-stage switch (`LPAF_STOCK_STAGES`) runs selected stages with AF3's original code while the others use AlphaFit's; with all stages switched off, AlphaFit's output was byte-identical to original AF3's, and with all on, to AlphaFit's (Supplementary Note 1).

#### Benchmarks

Inputs contained the deposited protein chains. MSAs and templates were computed once with the AF3 data pipeline and reused across runs. We supplied one size bucket per target, $K = 128\lceil N/128 \rceil$, except in limit-bracketing runs, which supplied larger buckets for the same target; sizes in tokens refer to $K$ unless the sequence length is given. Inference times are AF3's reported per-seed times. No compilation cache was used. Original AF3 compiles once, so its first seed includes compilation. AlphaFit plans and compiles every seed, so each of its seeds includes the compilation of every candidate program the planner tried (including those rejected as over budget) and the host transfers of the trunk pair; feature generation, loading the weights and writing outputs are excluded.

*Capacity benchmark.* We drew PDB entries released from 1 January 2023, after the AF3 training cutoff of 30 September 2021, stratified by residue count, with 500–7,000 protein residues, at most three distinct entities and 16 chains, and resolution of 3.5 Å or better. Additional targets bracketed the memory limits and extended the length range, giving 46 targets (Supplementary Table 5); six extension targets (9ZD1, 8CLL, 9X2A, 8JFL, 9B4H and 8HR9) exceed the 7,000-residue range, and 26 targets are also in the agreement benchmark. We ran two seeds with five samples per seed, recorded the largest successful bucket and the smallest observed out-of-memory failure, and timed unified memory against AlphaFit on the same device.

*Agreement benchmark.* The second benchmark used a prespecified target-selection rule, seeds and equivalence margins. Selection aimed for five single chains and five complexes per size bin, giving 31 single proteins and 40 complexes of 2–16 chains (396–6,696 unpadded tokens; Supplementary Table 3). On each of the 8, 16, 24 and 40 GB configurations, original AF3 and default AlphaFit ran up to their respective limits with five shared seeds. On the A100 we also forced the memory-saving path below the original limit. Above each original limit we compared AlphaFit with AF3 using unified memory on the same device, using the first seed. Unified memory was run up to the sizes expected to finish within about 20 h per seed, estimated from the capacity benchmark; a run that exhausted GPU memory, host memory or time ended the unified-memory series on that GPU for inputs of the same or larger size. Original AF3 also ran on the H200 with the shared seeds and five further seeds, which served as the reference above the A100 limit and as the seed-to-seed control.

*Hardware.* We used NVIDIA A30 (24 GB), A100 (40 GB) and H200 (141 GB) GPUs. For the 8 and 16 GB budgets, a helper process reserved GPU memory on an A30 and XLA's memory limit was scaled accordingly. All measured 8 and 16 GB results used these capped A30s: the limits and their timings (main-text Table 1 and Supplementary Table 6), the comparison with unified memory (Supplementary Table 8, main-text Fig. 2b) and the agreement benchmark. Two analyses used the A100 instead: the planner example for 8K97 (A100 capped at 16 GB) and the compile-only stage estimates (Supplementary Note 5). A cap keeps the compute and memory bandwidth of the host card. Budgets are named in GB and memory is reported in GiB. The unified-memory arm used AF3's documented settings: `TF_FORCE_UNIFIED_MEMORY=true`, `XLA_PYTHON_CLIENT_PREALLOCATE=false`, `XLA_CLIENT_MEM_FRACTION=3.2` (scaled by the cap divided by the device memory for capped budgets) and the pair-transition shard specification ((2048, None), (3072, 1024), (None, 512)). With these settings original AF3 wrote byte-identical model files with and without unified memory on the H200 (3 targets, 15 models). Runs that reached a wall-time or host-memory limit were recorded separately from completed runs.

#### Memory profiling

For the memory curves (main-text Fig. 3e and Supplementary Fig. 4), we ran one seed with five samples on the 24 GB A30 for 9VRC (1,536 tokens), 8PHE (1,664), 8TZ6 (2,176) and 11FW (2,560). GPU memory was allocated on demand and returned when freed (`XLA_PYTHON_CLIENT_PREALLOCATE=false`, `XLA_PYTHON_CLIENT_ALLOCATOR=platform`), so that the memory in use reflects what each program needs; with AF3's default preallocation, memory in use stays at 95% of the device throughout. We sampled GPU memory with `nvidia-smi` every 200 ms and timestamped AlphaFit's stage boundaries in its log. Each target ran with original AF3, with AlphaFit's code in all four stages at level 0, with the original code compiled as separate stage programs, and with AlphaFit's code in one stage at a time; for 8PHE we ran all 16 combinations. Peak memory includes the CUDA context and model parameters. For the memory occupied inside the compiled programs (Supplementary Fig. 5), we ran 8PHE on the A30 with XLA's buffer-assignment dumps enabled, with original AF3, with the original code compiled as separate stage programs, and with AlphaFit at level 0. For each program whose reserved workspace was at least 0.25 GiB, we read XLA's execution schedule and the live range and byte offset of every intermediate buffer in the workspace, and computed the bytes occupied at each position as the union of the byte ranges of the buffers live there, so buffers that share memory are counted once. Loop bodies appear once in the schedule; AF3's sampler loop is unrolled four steps at a time, so sampling is shown for one loop iteration of four denoising steps. Model parameters and the inputs and outputs of each program are not included. For the compile-only estimates, we compiled each stage of 8PHE padded to 2,048–7,168 tokens with original and AlphaFit code on the A100 and recorded XLA's memory analysis.

#### Structure comparison and statistics

For each seed, the top-ranked of five samples was scored against the deposited structure with OpenStructure: all-atom lDDT for local structure, TM-score from US-align for global structure and mean interface DockQ for complexes. We also recorded AF3's mean predicted lDDT (pLDDT). Identity was assessed by hashing the ATOM and HETATM records of each model mmCIF, and the confidence and ranking files, for matched seeds and sample indices. Model-to-model TM-scores and Cα RMSDs compared AlphaFit and AF3 models with the same seed and sample index after superposition; the seed-to-seed control compared sample $k$ of one AF3 seed with sample $k$ of another, and the within-seed control compared different samples of one seed. For accuracy scores, the top-ranked sample was selected independently in each arm.

*Chain mapping.* AF3 may label the copies of identical chains in a different order in two runs. Before comparing two models, we mapped copies of identical chains to one another with the assignment that minimises the Cα RMSD after superposition, and computed all model-to-model scores on the mapped chains.

Differences are AlphaFit minus AF3. Equivalence was tested with two one-sided $t$-tests on per-target mean differences at $\alpha = 0.05$, with prespecified margins of ±0.02 for lDDT, TM-score and DockQ and ±1 for mean pLDDT; the 90% confidence interval must lie wholly inside the margin. Each target contributes one mean over its available paired seeds, and only multichain targets contribute to DockQ. Squared Pearson correlations measure association across targets.

For the coverage analysis, we counted all unordered pairs of distinct reviewed human proteins in UniProtKB/Swiss-Prot (20,429 proteins; 2,409 of at least 1,000 residues). A pair fell within a limit when the two sequence lengths summed to at most that limit. Confidence intervals used 1,000 bootstrap resamples of the proteins (Supplementary Note 7).

### Supplementary Notes

#### Supplementary Note 1. Memory-saving techniques and the per-stage switch

On the memory-saving path, AlphaFit runs four separately compiled stages: the trunk, diffusion conditioning, diffusion sampling and the confidence heads. Supplementary Table 1 lists the techniques used in each stage and the corresponding algorithms (main-text Algorithm 1 and Supplementary Algorithms 1–3), and Supplementary Table 2 the block and sample-group sizes of each planner level.

The stage experiments used AlphaFit with three additional controls. `LPAF_AUTO_PREFER=patched` selects the memory-saving path even when the original program fits. `LPAF_STOCK_STAGES` lists the stages that run the original AF3 code on this path, with AF3's settings and one compiled program per stage; the switch names are `trunk`, `cond`, `diffusion` and `heads`, so that, for example, `trunk,heads` selects original code for those two stages and AlphaFit code for conditioning and sampling. `LPAF_FORCE_LEVEL` sets the starting level of the planner's search. All three switches are included in the public AlphaFit repository.

When conditioning uses original AF3 code, the sampling program computes conditioning internally and the trunk pair stays on the GPU during sampling. The runner passes the trunk pair in the format each stage expects; its values originate in bfloat16, so storing them in either bfloat16 or float32 preserves them. A stage that uses original code can still exhaust GPU memory.

On the 40 GB A100, the staged all-original configuration for 8PHE (1,664 tokens) reproduced the original AF3 coordinates, confidence files and rankings for two seeds and ten models, and the all-AlphaFit configuration reproduced the benchmark build on the forced path for the same samples. On two targets (ten models), repeated original AF3 runs on the same GPU and seed also produced identical outputs, so the run-to-run variation of AF3 on one GPU is zero in these tests.

#### Supplementary Note 2. Effect of each stage on the output

We used three single chains (9Y92 at 896 padded tokens, 9VRC at 1,536 and 8RFG at 2,816) and the complex 8PHE (1,664), all below the original A100 limit. We paired the first seed across configurations and used a second seed for 8PHE, giving 25 predictions per configuration (five target–seed pairs, five samples each). Two further complexes run in this experiment, 8ZLS and 8EKT, are excluded for the reason given in Supplementary Note 8. We compared the all-original and all-AlphaFit staged configurations with four configurations in which only one stage used AlphaFit code, and tested the sampling-only configuration at level 2, which uses 64-row blocks and denoises samples one at a time. All comparisons were against original AF3 on the same GPU, seed and sample index. We measured coordinate agreement after Cα superposition and also compared per-atom pLDDT, predicted aligned error (PAE) and sample ranking.

The trunk-only configuration reproduced the output changes seen when all stages used AlphaFit code (Supplementary Table 15). Over 25 models, the median $C\alpha$ RMSD was 0.53 Å for both configurations, and the largest deviation was 10.5 Å, for one 9Y92 sample (TM-score 0.84). With the trunk changed, per-atom pLDDT changed by up to 15.2 and the top-ranked sample changed in 2 of 5 target–seed pairs, so matched samples are usually within about 0.5 Å of AF3's but are not reproduced exactly.

Conditioning alone and level-2 sampling alone changed coordinates by at most 0.046 Å and 0.035 Å, respectively. Level-0 sampling reproduced the original coordinates, confidence files and rankings for all 25 models. Changing only the confidence heads preserved the coordinates of every matched sample and did not change the top-ranked sample. Each configuration switches a group of code changes for one stage, so the comparison measures the effect of the group at the tested inputs.

To test whether these differences come from rounding, we repeated the all-original and all-AlphaFit configurations at level 0 for 9Y92, 9VRC and 8PHE with the first seed on the A100, once in AF3's default bfloat16 precision and once in float32. For the float32 runs we turned off AF3's bfloat16 setting, so that the computations AF3 performs in bfloat16 ran in float32; the bfloat16 model parameters were converted to float32, which is exact, and AlphaFit kept the trunk pair in float32. We saved the trunk's single and pair representations in float32 and compared them, and the five samples, between the two codes. In float32 the relative difference (Frobenius norm of the difference divided by that of AF3's array) in the pair representation was 9 to 69 times smaller than in bfloat16, matched samples differed by at most 0.24 Å, and the top-ranked sample was the same for all three targets; in bfloat16 one 9Y92 sample differed by 10.5 Å and the top-ranked 8PHE sample changed (Supplementary Table 16). The differences between the two codes therefore arise from the order of floating-point operations, amplified by bfloat16 rounding, rather than from a change in the quantities computed. Float32 differences remain nonzero because the order of additions still differs.

#### Supplementary Note 3. Run time of each stage

Stage timings are execution times from the experiments in Supplementary Note 2, averaged across seeds, on the A100. For 8PHE (1,664 tokens) and 8RFG (2,816 tokens), the original-code trunk took 131 and 475 s and the AlphaFit trunk 140 and 443 s. AlphaFit's conditioning stage took 0.3 and 0.2 s. Sampling took 58 and 130 s with original code (including conditioning) and 74 and 171 s with AlphaFit at level 0. The heads took 3.6 and 13.9 s with original code and 4.2 and 14.7 s with AlphaFit. In the sampling-only configuration, moving from level 0 to level 2 increased sampling time from 79 to 190 s for 8PHE and from 182 to 479 s for 8RFG. Level 2 uses smaller blocks and denoises samples one at a time, so this comparison measures the cost of that combined setting.

#### Supplementary Note 4. GPU memory over time

AF3 by default preallocates 95% of GPU memory at start-up, so the memory in use reported by the driver does not show what inference needs. For the memory curves we disabled preallocation and used XLA's platform allocator, which requests memory from the driver when a buffer is created and returns it when the buffer is freed (`XLA_PYTHON_CLIENT_PREALLOCATE=false`, `XLA_PYTHON_CLIENT_ALLOCATOR=platform`). We sampled memory in use with `nvidia-smi` every 200 ms and recorded the start and end of each AlphaFit stage from timestamped log lines. All runs used the 24 GB A30, one seed and five samples; the curves include the CUDA context and model parameters.

Original AF3 compiles inference as one program, and XLA allocates one temporary buffer sized for the largest set of intermediates that are live at the same time anywhere in the program. Memory therefore jumps at the start of inference to a plateau held until the end (Supplementary Fig. 4). Splitting the original code into separate stage programs gives each program its own temporary buffer, which lowered the measured peak by 4–13%. With original conditioning, the sampling program computes the conditioning itself, so this split has three programs. With AlphaFit's code in all four stages the peak fell by 41–56% (Supplementary Table 17). The plateaus are flat because each stage's temporary buffer is allocated once; inside the buffer, the occupied bytes vary from operation to operation.

To show this variation, we dumped XLA's buffer assignment for 8PHE (1,664 tokens) and reconstructed the bytes occupied by live intermediates at each point of the compiled program (Supplementary Fig. 5; the original AF3 and AlphaFit traces are also shown in main-text Fig. 3d). In the single original program, the reserved workspace (9.6 GiB) is set by the peak in the combined conditioning and sampling part (9.2 GiB), whereas the trunk and heads need less (7.9 and 8.0 GiB). Splitting the original code into its three stage programs gave workspaces of 7.2, 6.5 and 6.7 GiB, below the peaks of the same parts inside the single program. AlphaFit's code reduces the four workspaces to 4.5, 1.2, 2.3 and 4.0 GiB.

#### Supplementary Note 5. Compiler-estimated memory by stage

We compiled the complex 8PHE on the A100 at 2,048, 3,072, 4,096, 5,120, 6,144 and 7,168 padded tokens without running inference. For each program we summed XLA's argument, temporary and output buffers and subtracted aliased bytes; for stages compiled as several programs we used the largest program. We collected estimates from the all-original staged configuration and from AlphaFit with a budget set below every candidate's requirement; we report the program this low-budget search selected for each stage. The search can stop before the smallest blocks when a smaller block no longer lowers the estimate (main-text Algorithm 2). Because original AF3 computes conditioning inside the sampler, we compare that program with the larger of AlphaFit's conditioning and sampling estimates.

The original-code trunk, combined diffusion stage and heads had similar estimates (47.2, 40.8 and 38.7 GiB at 4,096 tokens), and AlphaFit reduced them 3.4–4.7-fold across 4,096–6,144 tokens (Supplementary Fig. 6 and Supplementary Table 18). To estimate how a single stage limits input size, we fitted $a + bK^2$ to each stage's estimates and chose the largest 128-token bucket for which every stage fitted the available budget (Supplementary Table 19). With original code in either the trunk or the heads, the estimated limits stayed close to the all-original configuration; at 40 GB, enabling AlphaFit in either of those stages alone left the estimate at 3,840 tokens, whereas all four stages raised it to 7,808. These fitted limits describe relative capacity for one padded target; they omit arrays held between programs and extrapolate beyond the measured sizes for some budgets. They match the measured limits at 8 and 16 GB and exceed the largest completed sizes by 640, 384 and 128 tokens at 24, 40 and 141 GB; at 24 GB the fitted 6,016 tokens is an observed failure, and at 40 and 141 GB the fitted limits lie between the largest success and the first failure. The sampling-only configuration with original conditioning was omitted because its combined program was outside the compile-only sweep.

#### Supplementary Note 6. Agreement with AF3 using unified memory, by GPU

Above each original GPU-only limit, AlphaFit was compared with original AF3 using unified memory on the same GPU and seed (main-text Fig. 3b,c). This comparison covered 46 targets in 94 target–GPU comparisons (19, 21, 29 and 25 at 8, 16, 24 and 40 GB; Supplementary Note 8). For the top-ranked predictions, squared correlations between the two methods were 0.943–0.999 for the AF3 ranking score, 0.998–0.999 for ipTM (complexes), 0.997–1.000 for lDDT, 0.998–0.999 for TM-score, 0.997–0.999 for DockQ and 0.999 for mean pLDDT. For each target we also paired all five AlphaFit and AF3 predictions by seed and sample index; the median model-to-model TM-score was 0.993–0.999 across GPUs, compared with 0.891–0.951 between matched sample indices of two original AF3 seeds for the same targets and 0.907–0.955 between different samples of one AF3 seed. TM-scores below 0.9 occurred in 9 of 95, 20 of 105, 22 of 145 and 13 of 125 AlphaFit–AF3 model pairs at 8, 16, 24 and 40 GB, and below 0.5 in 1, 3, 5 and 3; between AF3 seeds the corresponding counts were 37 of 95, 51 of 105, 75 of 145 and 66 of 125 below 0.9, and 3, 5, 14 and 14 below 0.5. The seed control used two original AF3 seeds on the A100 for inputs up to 3,072 tokens and on the H200 for larger inputs. Model-to-model TM-scores used C$\alpha$ superposition of corresponding residues after mapping copies of identical chains (Supplementary Methods).

Supplementary Tables 10–14 give the remaining agreement results: byte-identity per GPU when original AF3 fitted (Supplementary Table 10), equivalence tests for lDDT, TM-score and DockQ (Supplementary Table 11), equivalence tests for mean pLDDT, pTM and ipTM (Supplementary Table 12), the same tests applied to original AF3 against itself across seeds and GPUs (Supplementary Table 13), and the size of AlphaFit's differences relative to AF3's seed-to-seed differences (Supplementary Table 14).

#### Supplementary Note 7. Length distributions of human proteins and protein pairs

We used the lengths of 20,429 reviewed human proteins from UniProtKB/Swiss-Prot (Supplementary Fig. 1a). We counted each unordered pair of distinct proteins once, giving 209 million pairs, and computed the distribution of their combined lengths exactly from the length counts (Supplementary Fig. 1b). Of these pairs, 44.0% have a combined length of at least 1,000 residues. For the coverage analysis (main-text Fig. 2c) we selected the 2,409 proteins of at least 1,000 residues; all pairs among them have a combined length of at least 2,000 residues. For each GPU and method we counted the fraction of pairs whose combined length was at most the measured token limit (Supplementary Fig. 1c and Supplementary Table 7). Confidence intervals used 1,000 bootstrap resamples of the proteins. Supplementary Fig. 1d and Supplementary Table 7 give the corresponding fractions of PDB entries by size in tokens. These estimates show eligibility by input length among all possible pairs, not measured interactions or prediction success; they do not account for MSA depth, ligands or structural difficulty.

#### Supplementary Note 8. Complexes excluded from the agreement analyses

The agreement analyses ask whether AlphaFit reproduces AF3’s prediction for the same input, seed and sample. This question is only informative when original AF3 itself gives a reproducible answer. For some complexes, mostly homo-oligomers, it did not: in different runs of original AF3, each chain folded the same way, but the copies were packed together in different arrangements. A difference between AlphaFit and AF3 for such a complex cannot be told apart from AF3’s own variation, and the comparison would measure which arrangement each run happened to adopt rather than whether AlphaFit computes the same prediction.

We therefore excluded every complex for which two of original AF3’s own predictions differed in chain arrangement. This rule, including its 5 Å and threefold thresholds, was not part of the prespecified analysis plan: it was defined after the benchmark runs had completed and after differences in chain arrangement had been seen in the outputs. The target selection, seeds and equivalence margins were prespecified. The rule uses original AF3 only and never AlphaFit’s output. Two predictions were classed as differently arranged when, after the copies of identical chains were mapped to one another with the assignment that minimises the $C\alpha$ RMSD (Supplementary Methods), the whole complex still deviated by more than 5 Å and by more than three times the RMSD of its worst-matching single chain, so that the chains agreed individually and differed only in their placement. US-align in multimer mode, which searches the chain mapping itself, confirmed that these are different arrangements and not mislabelled chains: for the 46 differently arranged AlphaFit–AF3 model pairs above the original limits, all from seven of the excluded complexes, it found whole-complex TM-scores of 0.35–0.63 (median per complex), while single chains matched within 0.3–3.8 Å. We checked all of original AF3’s own pairs: the top-ranked models of different seeds on the A100 and on the H200, the same seeds on the A100 and the H200, and the samples and seeds of the runs that served as the unified-memory reference.

Fifteen of the 40 complexes met this criterion (Supplementary Table 4); 14 contain 2–16 copies of the same chain, and in the remaining one, the heterotrimer 8QL5, the three different chains were docked against each other in different ways. Across them, 247 of 470 pairs of original AF3’s own predictions (53%) differed in arrangement, against none of 810 pairs for the 25 retained complexes. Original AF3 also predicted most of these assemblies poorly: the median over complexes of AF3’s median TM-score against the deposited structure was 0.45, against 0.97 for the retained complexes, and was below 0.8 for 12 of the 15, with median DockQ 0.28 against 0.68. For three of them (8QL5, 8YY6 and 9QFJ) AF3’s best arrangement was close to the deposited one, but AF3 did not reproduce it consistently across seeds.

The exclusion applies to every comparison of structures or scores between AlphaFit and AF3 (main-text Fig. 3a–c and Table 2, Supplementary Fig. 3, Supplementary Notes 2 and 6 and Supplementary Tables 11–15) and to the original-AF3 controls, so that all comparisons use the same targets: 31 single proteins and 25 complexes. Byte-identity (Supplementary Table 10), which compares files and is unaffected by arrangement, and the capacity and runtime benchmarks, which measure whether and how fast inference completes, include all targets. Among the retained complexes, AlphaFit and AF3 differed in arrangement for one complex and seed (8PMI, 2,560 tokens, on the memory-saving path at 16 and 40 GB); this prediction is included in all results and accounts for the one equivalence interval that crosses its margin (DockQ for the memory-saving path forced below the original limit; Supplementary Table 11).

### Supplementary Figures

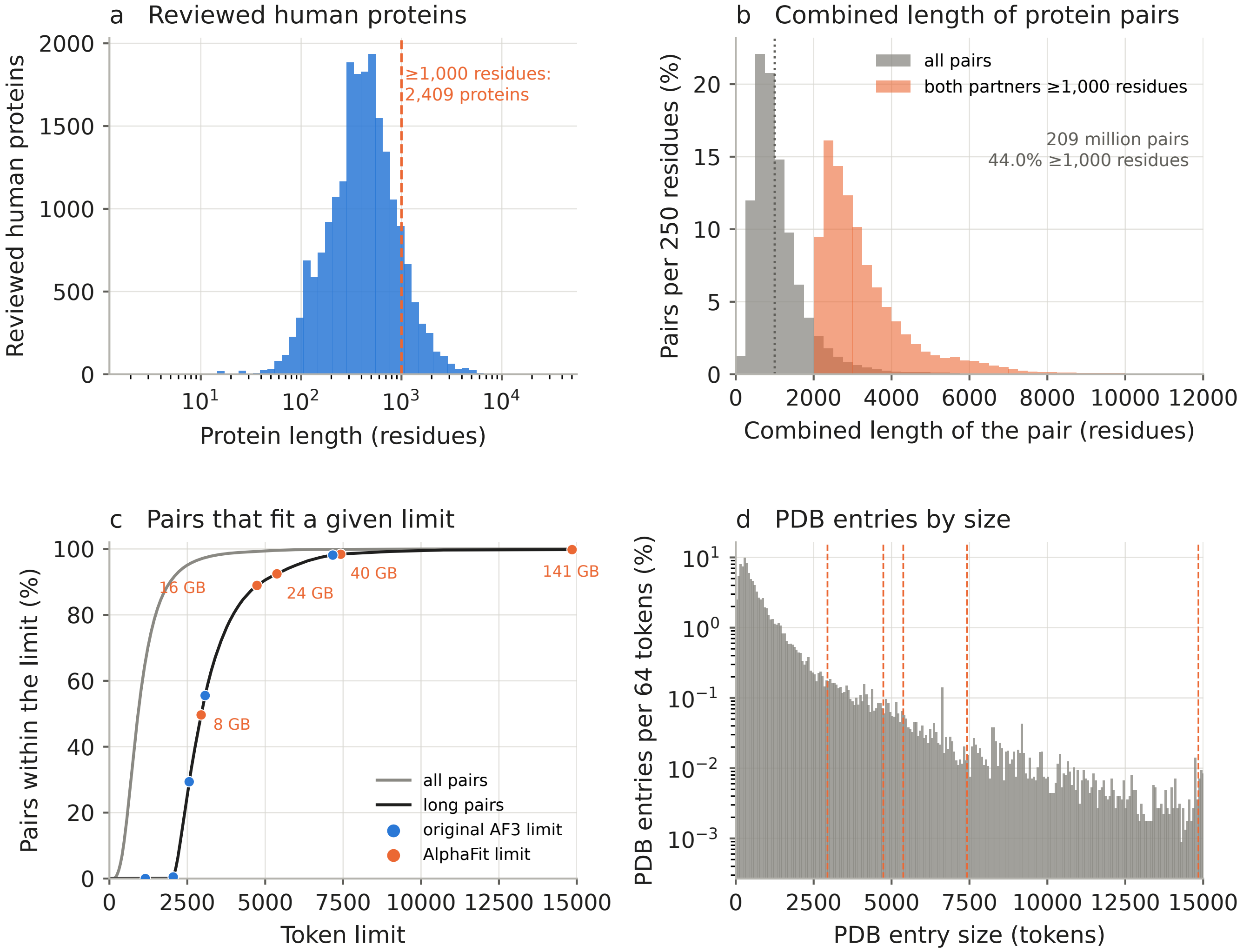


**Supplementary Fig. 1 | Length distributions of reviewed human proteins and protein pairs.** **a**, Lengths of 20,429 reviewed human proteins (UniProtKB/Swiss-Prot); the dashed line marks 1,000 residues, the minimum length of each partner in the coverage analysis. **b**, Combined length of all unordered pairs of distinct proteins (grey) and of pairs in which both partners have at least 1,000 residues (orange), as a percentage of each set per 250-residue bin. **c**, Fraction of all pairs (grey) and long pairs (black) whose combined length is within a given token limit; points mark the measured limits of original AF3 (blue) and AlphaFit (orange) on each GPU. **d**, Distribution of PDB entries by size in tokens (log scale); dashed lines mark AlphaFit’s limits on the 8, 16, 24, 40 and 141 GB GPUs.

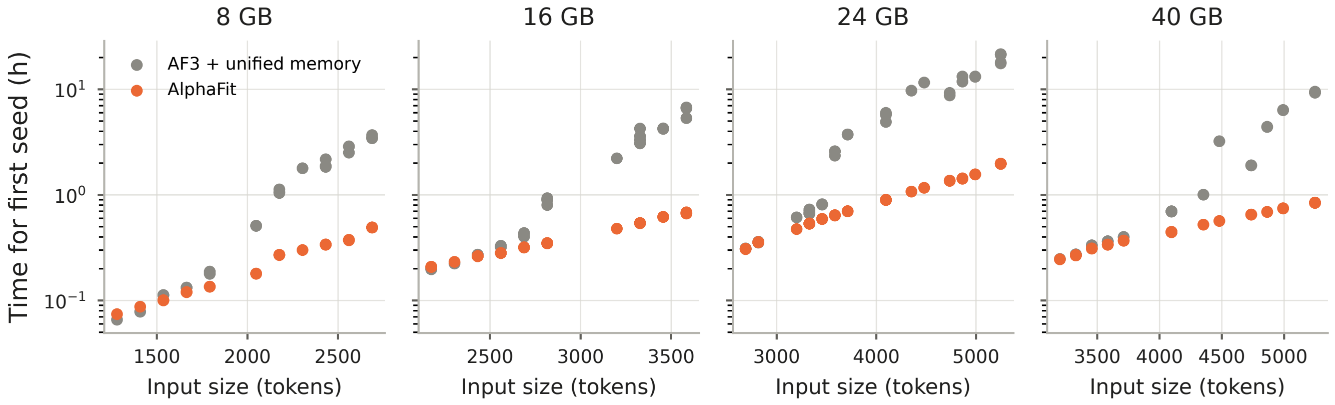


**Supplementary Fig. 2 | Inference time against input size, AlphaFit and AF3 with unified memory.** Time for the first seed, including compilation, for every input above the original GPU-only limit in the agreement benchmark, on the same GPU (log scale). The 8 and 16 GB budgets were set on an A30. Per-input values are given in Supplementary Table 8.

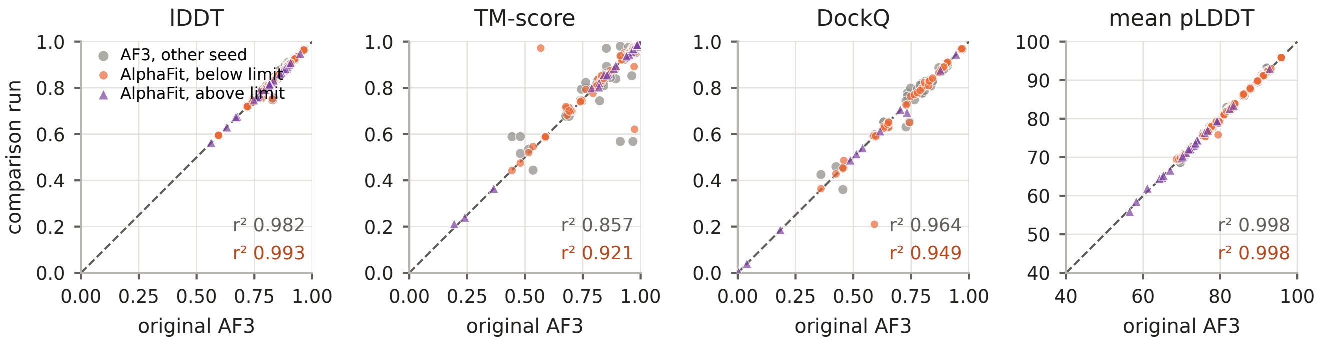


**Supplementary Fig. 3 | Top-ranked model scores, AlphaFit against original AF3, pooled over comparisons on the A100.** Scores against the deposited structures for AlphaFit against original AF3 with the same seed (orange circles, memory-saving path forced below the original limit, 28 targets, five seeds; purple triangles, AlphaFit against AF3 with unified memory above the limit, 25 targets, one seed) and for original AF3 against itself with another seed (grey, 28 targets). Mean pLDDT is model confidence; DockQ includes complexes only. Squared Pearson correlations are given for AF3 seed-to-seed (grey) and AlphaFit (orange). The groups differ in targets and in the number of seeds, so they are shown together for illustration and tested separately in Supplementary Tables 11 and 13.

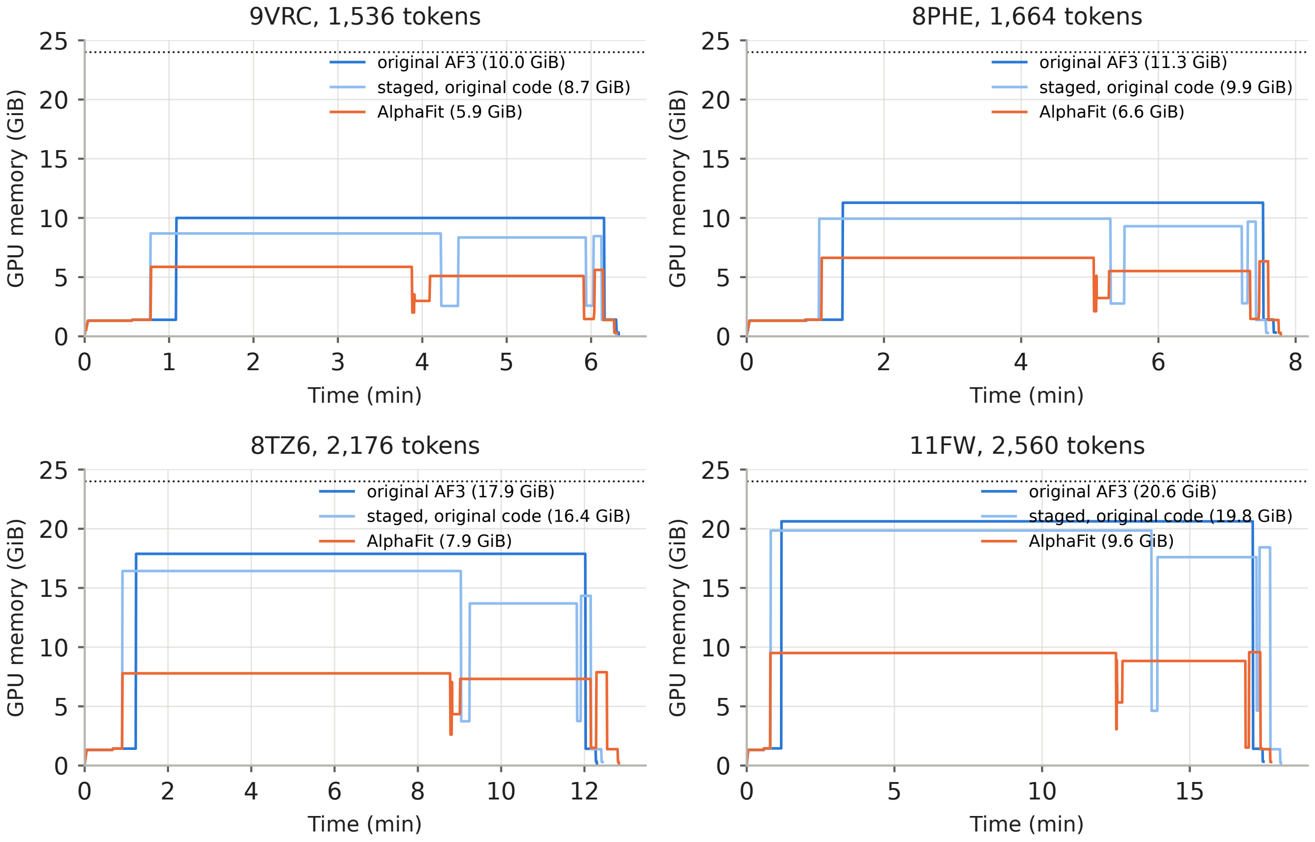


**Supplementary Fig. 4 | GPU memory over time for four targets on the 24 GB A30.** Memory in use, sampled every 200 ms with on-demand allocation, for original AF3 (dark blue), the four stages compiled separately with original code (light blue) and AlphaFit (orange); one seed with five samples. Peaks are given in the legends; the dotted line marks the device's memory. Per-stage peaks and times are given in Supplementary Table 17.

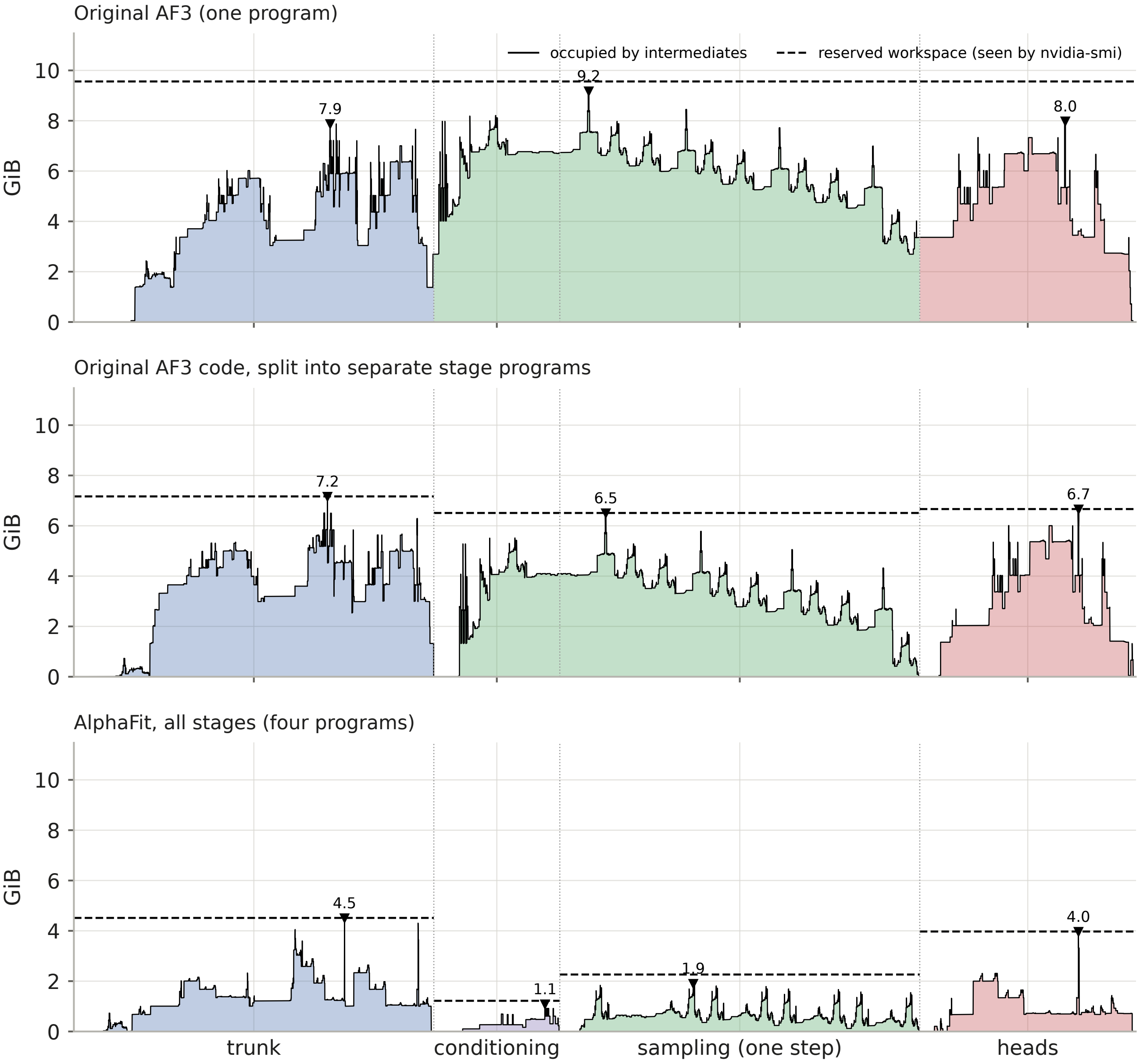


**Supplementary Fig. 5 | Bytes occupied by intermediates across the compiled programs for 8PHE (1,664 tokens).** Reconstructed from XLA's buffer assignment on the A30. Solid lines show the bytes occupied by live intermediates at each point of the program, grouped by stage (sampling shows one denoising step); dashed lines show the reserved temporary workspace, which is what the GPU must provide. Top, original AF3 compiled as one program; middle, the original code compiled as separate stage programs; bottom, AlphaFit's four programs. Numbers mark each stage's peak in GiB. Model parameters (0.4–2.5 GiB depending on the stage) are not included.

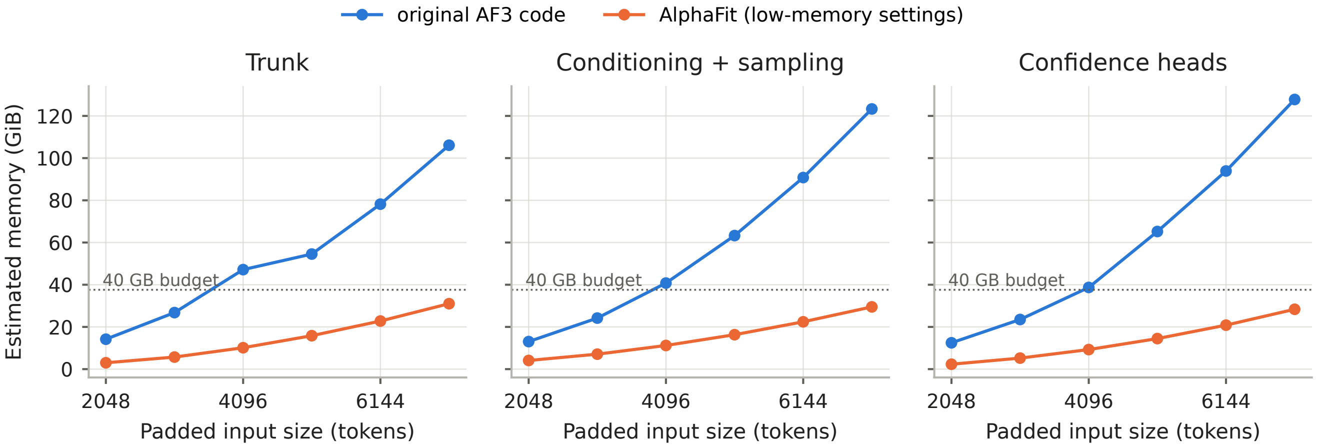


**Supplementary Fig. 6 | XLA memory estimates by stage against input size.** Estimates for original AF3 code (blue) and AlphaFit's lowest-memory configuration (orange) on the A100, for the complex 8PHE padded to six sizes. The conditioning-and-sampling panel compares the original combined program with the larger of AlphaFit's conditioning and sampling estimates. The dotted line marks the usable 40 GB budget. Values are given in Supplementary Table 18.

### Supplementary Tables

**Supplementary Table 1 | Memory-saving techniques in each stage.** Algorithm 1 is in the main text and Supplementary Algorithms 1–3 in the Supplementary Methods.

| Stage | AlphaFit's code |
| --- | --- |
| Trunk | In-place block-wise residual updates of the pair transition and triangle attention; block-wise triangle multiplication with a fixed operand layout (Algorithm 1); row blocks for the pair embedding, outer-product mean and single-attention logits; bfloat16 pair carry; optimization barriers against extra pair copies; layer-by-layer execution when the whole stage does not fit |
| Conditioning | Static pair conditioning and atom-attention pair biases computed once, in row blocks (Supplementary Algorithm 1); trunk pair moved to host memory during sampling, or streamed from it in row blocks |
| Sampling | Samples denoised in groups with their original random keys; query-blocked token attention with pair-bias rows computed inside each block (Supplementary Algorithm 2) |
| Confidence heads | Trunk pair copied back from host memory; the trunk's Pairformer techniques for the four head blocks; PDE, PAE and TM-score terms computed and reduced in row blocks (Supplementary Algorithm 3); layer-by-layer execution when needed |

**Supplementary Table 2 | Planner levels.** Block size $b$ and maximum sample-group size $g$ (for five samples) at each level, and the caps on AF3's pair-transition and pair-attention chunk sizes (rows). The planner selects the first level whose XLA estimate fits the budget, separately for each stage (main-text Algorithm 2).

| Level | Block $b$ (rows) | Group $g$ (samples) | Pair-transition chunk | Pair-attention chunk |
| ---: | ---: | ---: | ---: | ---: |
| 0 | 256 | 5 | AF3 default | AF3 default |
| 1 | 128 | 2 | 1,024 | 64 |
| 2 | 64 | 1 | 512 | 32 |
| 3 | 32 | 1 | 256 | 16 |
| 4 | 16 | 1 | 128 | 8 |
| 5 | 16 | 1 | 64 | 4 |

**Supplementary Table 3 | Targets of the agreement benchmark.** 31 single proteins and 40 protein complexes released after the AF3 training cutoff. Tokens are unpadded; the bucket is the padded size used. Fifteen complexes are excluded from the agreement analyses (Supplementary Note 8 and Supplementary Table 4).

| PDB | Type | Tokens | Bucket |
| --- | --- | ---: | ---: |
| 8SM0 | complex | 560 | 640 |
| 9MXB | complex | 985 | 1,024 |
| 8ZLS | complex | 1,040 | 1,152 |
| 8QL5 | complex | 1,065 | 1,152 |
| 9SE9 | complex | 1,120 | 1,152 |
| 8FOR | complex | 1,620 | 1,664 |
| 8PHE | complex | 1,624 | 1,664 |
| 9PS3 | complex | 1,755 | 1,792 |
| 9NO3 | complex | 2,024 | 2,048 |
| 9MLY | complex | 2,030 | 2,048 |
| 8TZ6 | complex | 2,145 | 2,176 |
| 9P95 | complex | 2,169 | 2,176 |
| 9PXR | complex | 2,320 | 2,432 |
| 8Q3O | complex | 2,514 | 2,560 |
| 8PMI | complex | 2,538 | 2,560 |
| 8BY8 | complex | 2,608 | 2,688 |
| 8UC7 | complex | 2,640 | 2,688 |
| 7SVH | complex | 2,648 | 2,688 |
| 9QFJ | complex | 2,700 | 2,816 |
| 8EKT | complex | 2,760 | 2,816 |
| 9Q9N | complex | 3,219 | 3,328 |
| 8YY6 | complex | 3,312 | 3,328 |
| 8SF6 | complex | 3,464 | 3,584 |
| 9LEZ | complex | 3,525 | 3,584 |
| 7FS5 | complex | 3,576 | 3,584 |
| 9RT2 | complex | 3,596 | 3,712 |
| 31HY | complex | 3,612 | 3,712 |
| 8FTY | complex | 4,072 | 4,096 |
| 9PWF | complex | 4,416 | 4,480 |
| 8T7Z | complex | 4,680 | 4,736 |
| 9Z22 | complex | 4,856 | 4,864 |
| 9ZA3 | complex | 4,956 | 4,992 |
| 20YY | complex | 5,157 | 5,248 |
| 9CZO | complex | 5,180 | 5,248 |
| 9BW6 | complex | 5,234 | 5,248 |
| 9P3P | complex | 5,900 | 6,016 |
| 9X3V | complex | 6,000 | 6,016 |
| 37BQ | complex | 6,130 | 6,144 |
| 8UB4 | complex | 6,301 | 6,400 |
| 8Y7S | complex | 6,696 | 6,784 |
| 9T8G | single chain | 396 | 512 |
| 9FZO | single chain | 517 | 640 |
| 7XON | single chain | 547 | 640 |
| 7HKC | single chain | 637 | 640 |
| 9Y92 | single chain | 854 | 896 |
| 8QED | single chain | 1,170 | 1,280 |
| 8TQM | single chain | 1,319 | 1,408 |
| 9VTN | single chain | 1,501 | 1,536 |
| 9VRC | single chain | 1,505 | 1,536 |
| 9SEA | single chain | 1,767 | 1,792 |
| 8Y1P | single chain | 2,146 | 2,176 |
| 8P1L | single chain | 2,196 | 2,304 |
| 8JB5 | single chain | 2,372 | 2,432 |
| 9OHC | single chain | 2,372 | 2,432 |
| 11FW | single chain | 2,493 | 2,560 |
| 8RFG | single chain | 2,799 | 2,816 |
| 8VDP | single chain | 2,804 | 2,816 |
| 8FCY | single chain | 3,130 | 3,200 |
| 9QBB | single chain | 3,223 | 3,328 |
| 9EGK | single chain | 3,276 | 3,328 |
| 8FJP | single chain | 3,364 | 3,456 |
| 27PT | single chain | 3,367 | 3,456 |
| 26KB | single chain | 3,974 | 4,096 |
| 25XL | single chain | 3,989 | 4,096 |
| 9MFV | single chain | 4,092 | 4,096 |
| 9QX5 | single chain | 4,284 | 4,352 |
| 9DGP | single chain | 4,646 | 4,736 |
| 9JW1 | single chain | 4,841 | 4,864 |
| 8E2H | single chain | 4,888 | 4,992 |
| 33HM | single chain | 5,188 | 5,248 |

| PDB | Type | Tokens | Bucket |
|---|---|---:|---:|
| 8S24 | single chain | 5,247 | 5,248 |

**Supplementary Table 4 | Complexes for which original AF3 did not reproduce its own chain arrangement.** For each complex excluded from the agreement analyses: pairs of original AF3's own predictions (top-ranked models of different seeds on the A100 and H200, the same seeds on both GPUs, and samples and seeds of the unified-memory reference runs) that differed in chain arrangement after optimal mapping of identical chains, and the DockQ and TM-score of original AF3's top-ranked models against the deposited structure (median, and range for DockQ, over seeds). The last row summarises the 25 retained complexes (ranges are of per-complex medians).

| PDB | Tokens | AF3 pairs with different arrangement | AF3 DockQ, median [range] | AF3 TM-score, median |
|---|---:|---:|---:|---:|
| 8ZLS | 1,040 | 12 of 20 | 0.08 [0.03–0.26] | 0.65 |
| 8QL5 | 1,065 | 12 of 20 | 0.55 [0.43–0.84] | 0.91 |
| 9SE9 | 1,120 | 2 of 20 | 0.23 [0.14–0.25] | 0.45 |
| 8FOR | 1,620 | 9 of 35 | 0.28 [0.27–0.29] | 0.43 |
| 9PS3 | 1,755 | 14 of 35 | 0.01 [0.00–0.02] | 0.34 |
| 9NO3 | 2,024 | 35 of 35 | 0.02 [0.01–0.03] | 0.38 |
| 7SVH | 2,648 | 32 of 55 | 0.66 [0.64–0.67] | 0.63 |
| 9QFJ | 2,700 | 40 of 45 | 0.59 [0.19–0.66] | 0.83 |
| 8EKT | 2,760 | 18 of 45 | 0.02 [0.01–0.04] | 0.29 |
| 8YY6 | 3,312 | 2 of 40 | 0.72 [0.34–0.76] | 0.95 |
| 8SF6 | 3,464 | 32 of 40 | 0.52 [0.52–0.53] | 0.52 |
| 7FS5 | 3,576 | 2 of 40 | 0.86 [0.86–0.87] | 0.55 |
| 8FTY | 4,072 | 30 of 30 | 0.01 [0.00–0.02] | 0.24 |
| 9X3V | 6,000 | 5 of 5 | 0.14 [0.12–0.26] | 0.19 |
| 8Y7S | 6,696 | 2 of 5 | 0.44 [0.41–0.57] | 0.34 |
| Retained complexes (25) | 560–6,301 | 0 of 810 | 0.68 [0.00–0.97] | 0.97 |

**Supplementary Table 5 | Targets of the capacity benchmark.** PDB entries used to measure the largest completed input and the runtime against unified memory.

| PDB | Tokens | Chains | Released | Method | Resolution (Å) |
|---|---:|---:|---|---|---:|
| 9FPW | 526 | 2 | 2025-06-25 | X-ray | 1.90 |
| 8SM0 | 560 | 2 | 2024-05-01 | X-ray | 1.68 |
| 9MXB | 985 | 2 | 2025-09-10 | X-ray | 2.37 |
| 8ZLS | 1,040 | 2 | 2025-08-13 | X-ray | 2.21 |
| 8QL5 | 1,065 | 3 | 2024-10-02 | X-ray | 1.80 |
| 9SE9 | 1,120 | 4 | 2026-08-26 | X-ray | 1.97 |
| 9VI0 | 1,251 | 2 | 2026-10-07 | EM | 2.73 |
| 8FFT | 1,480 | 4 | 2023-04-12 | X-ray | 2.10 |
| 8FOR | 1,620 | 6 | 2024-01-10 | X-ray | 2.20 |
| 8PHE | 1,624 | 4 | 2024-01-24 | EM | 3.10 |
| 9PS3 | 1,755 | 3 | 2025-09-10 | EM | 2.62 |
| 9TGP | 1,836 | 2 | 2026-11-11 | EM | 3.38 |
| 9SPZ | 1,878 | 4 | 2026-07-29 | X-ray | 1.37 |
| 9NO3 | 2,024 | 4 | 2025-10-08 | X-ray | 2.05 |
| 9MLY | 2,030 | 4 | 2025-04-30 | EM | 2.33 |
| 8TZ6 | 2,145 | 3 | 2024-03-13 | EM | 2.69 |
| 9P95 | 2,169 | 3 | 2025-09-24 | EM | 3.05 |
| 8P1L | 2,196 | 1 | 2024-05-22 | EM | 3.30 |
| 8Q3O | 2,514 | 6 | 2023-09-27 | EM | 3.00 |
| 8PMI | 2,538 | 6 | 2024-04-17 | X-ray | 2.83 |
| 8BY8 | 2,608 | 2 | 2024-01-10 | EM | 2.50 |
| 7SVH | 2,648 | 8 | 2023-01-25 | X-ray | 1.56 |
| 8EKT | 2,760 | 6 | 2023-08-02 | X-ray | 2.29 |
| 9QTN | 3,050 | 10 | 2026-02-18 | EM | 2.28 |
| 8SF6 | 3,464 | 8 | 2023-12-27 | X-ray | 1.70 |
| 9RT2 | 3,596 | 12 | 2026-02-18 | EM | 2.60 |
| 31HY | 3,612 | 6 | 2026-09-30 | EM | 3.40 |
| 8V0W | 3,852 | 3 | 2024-06-12 | EM | 3.30 |
| 7XYL | 4,096 | 8 | 2023-05-31 | X-ray | 2.10 |

| PDB | Tokens | Chains | Released | Method | Resolution (Å) |
| --- | ---: | ---: | --- | --- | ---: |
| 8K97 | 4,392 | 6 | 2024-08-07 | EM | 2.73 |
| 9DGP | 4,646 | 1 | 2025-09-10 | EM | 3.50 |
| 8T7Z | 4,680 | 6 | 2023-07-05 | X-ray | 2.70 |
| 9CZO | 5,180 | 8 | 2025-03-05 | EM | 2.87 |
| 9BW6 | 5,234 | 4 | 2025-02-05 | EM | 2.90 |
| 9NV1 | 5,327 | 7 | 2025-10-01 | EM | 2.99 |
| 8SRG | 5,976 | 4 | 2024-05-15 | EM | 3.03 |
| 38RX | 6,062 | 7 | 2026-09-30 | EM | 2.40 |
| 8OXP | 6,368 | 2 | 2023-09-27 | EM | 2.60 |
| 9HAQ | 6,608 | 16 | 2025-11-12 | X-ray | 2.69 |
| 8Y7S | 6,696 | 12 | 2025-02-12 | X-ray | 2.68 |
| 9ZD1 | 7,384 | 6 | 2026-08-05 | EM | 3.20 |
| 8CLL | 7,810 | 6 | 2023-06-21 | EM | 3.40 |
| 9X2A | 8,014 | 2 | 2026-04-08 | EM | 3.36 |
| 8JFL | 10,812 | 12 | 2024-04-03 | EM | 2.90 |
| 9B4H | 12,546 | 3 | 2024-04-10 | EM | 3.10 |
| 8HR9 | 13,258 | 14 | 2023-02-01 | EM | 3.03 |

**Supplementary Table 6 | Runs that set the limits in main-text Table 1.** Largest completed input and smallest observed out-of-memory failure for each memory budget and method, with unified memory disabled. Tokens, unpadded length of the target; bucket, padded size supplied. Several limits were bracketed by supplying a bucket larger than the target's own size. Time, AF3's reported inference time for the first seed, including compilation. Level, highest planner level used (AlphaFit only, where logged).

| Budget (GPU) | Method | Largest completed: target (tokens) → bucket | Time (h) | Level | First failure: target (tokens) → bucket |
| --- | --- | --- | ---: | ---: | --- |
| 8 GB (A30, capped) | Original AF3 | 8QL5 (1,065) → 1,152 | 0.05 | — | 9VI0 (1,251) → 1,280 |
| 8 GB (A30, capped) | AlphaFit | 8EKT (2,760) → 2,944 | 0.64 | 3 | 8EKT (2,760) → 3,072 |
| 16 GB (A30, capped) | Original AF3 | 9NO3 (2,024) → 2,048 | 0.17 | — | 8TZ6 (2,145) → 2,176 |
| 16 GB (A30, capped) | AlphaFit | 9DGP (4,646) → 4,736 | 1.83 | 5 | 9CZO (5,180) → 5,248 |
| 24 GB (A30) | Original AF3 | 8PMI (2,538) → 2,560 | 0.27 | — | 8BY8 (2,608) → 2,688 |
| 24 GB (A30) | AlphaFit | 9NV1 (5,327) → 5,376 | 2.07 | — | 8SRG (5,976) → 6,016 |
| 40 GB (A100) | Original AF3 | 9QTN (3,050) → 3,072 | 0.22 | — | 8SF6 (3,464) → 3,584 |
| 40 GB (A100) | AlphaFit | 9ZD1 (7,384) → 7,424 | 2.46 | — | 8CLL (7,810) → 7,936 |
| 141 GB (H200) | Original AF3 | 8Y7S (6,696) → 7,168 | 0.85 | — | 8Y7S (6,696) → 7,296 |
| 141 GB (H200) | AlphaFit | 8HR9 (13,258) → 14,848 | 7.44 | 4 | 8HR9 (13,258) → 15,360 |

**Supplementary Table 7 | Coverage of human protein pairs and PDB entries by the measured token limits.** Long pairs: both partners have at least 1,000 residues (2,409 proteins). Confidence intervals from 1,000 bootstrap resamples of proteins.

| GPU memory | Limit, AF3 / AlphaFit (tokens) | All human pairs (%), AF3 / AlphaFit | Long pairs (%), AF3 [95% CI] | Long pairs (%), AlphaFit [95% CI] | PDB entries (%), AF3 / AlphaFit |
| --- | ---: | ---: | ---: | ---: | ---: |
| 8 GB | 1,152 / 2,944 | 65.8 / 97.0 | 0.0 [0.0, 0.0] | 49.6 [47.0, 52.0] | 78.7 / 93.6 |
| 16 GB | 2,048 / 4,736 | 91.3 / 99.3 | 0.5 [0.4, 0.6] | 88.9 [87.4, 90.3] | 89.9 / 96.8 |
| 24 GB | 2,560 / 5,376 | 95.4 / 99.6 | 29.4 [27.2, 31.4] | 92.5 [91.2, 93.6] | 92.4 / 97.4 |
| 40 GB | 3,072 / 7,424 | 97.4 / 99.9 | 55.5 [52.9, 58.0] | 98.4 [97.8, 99.0] | 93.9 / 98.4 |
| 141 GB | 7,168 / 14,848 | 99.9 / 100.0 | 98.1 [97.5, 98.8] | 99.8 [99.5, 100.0] | 98.4 / 99.5 |

**Supplementary Table 8 | Inference time of AlphaFit and of original AF3 with unified memory, per input.** Time for the first seed including compilation, on the same GPU, for the 115 target–budget pairs above the original GPU-only limit that both methods completed. AlphaFit also completed the other 19 eligible pairs. For these, unified memory exceeded its memory ceiling (8RFG, 2,816 tokens, at 8 GB; the three other 2,816-token inputs at 8 GB were then not run, as prespecified) or was not run because the input lay above the prespecified range of about 20 h per seed (10 inputs of 3,712–4,736 tokens at 16 GB and 5 inputs of 6,016–6,784 tokens at 40 GB). Ratio, unified-memory time divided by AlphaFit time.

| GPU memory | Target | Tokens | AlphaFit (h) | AF3 + UM (h) | Ratio |
| --- | --- | ---: | ---: | ---: | ---: |
| 8 GB | 8QED | 1,280 | 0.07 | 0.07 | 0.89 |
| 8 GB | 8TQM | 1,408 | 0.09 | 0.08 | 0.90 |
| 8 GB | 9VRC | 1,536 | 0.10 | 0.11 | 1.12 |
| 8 GB | 9VTN | 1,536 | 0.10 | 0.11 | 1.12 |
| 8 GB | 8FOR | 1,664 | 0.12 | 0.13 | 1.10 |
| 8 GB | 8PHE | 1,664 | 0.12 | 0.13 | 1.10 |
| 8 GB | 9PS3 | 1,792 | 0.14 | 0.18 | 1.32 |
| 8 GB | 9SEA | 1,792 | 0.14 | 0.19 | 1.39 |
| 8 GB | 9MLY | 2,048 | 0.18 | 0.51 | 2.84 |
| 8 GB | 9NO3 | 2,048 | 0.18 | 0.51 | 2.84 |
| 8 GB | 8TZ6 | 2,176 | 0.27 | 1.04 | 3.85 |
| 8 GB | 8Y1P | 2,176 | 0.27 | 1.07 | 3.97 |
| 8 GB | 9P95 | 2,176 | 0.27 | 1.13 | 4.16 |
| 8 GB | 8P1L | 2,304 | 0.30 | 1.79 | 5.95 |
| 8 GB | 8JB5 | 2,432 | 0.34 | 2.17 | 6.42 |
| 8 GB | 9OHC | 2,432 | 0.34 | 1.84 | 5.46 |
| 8 GB | 9PXR | 2,432 | 0.34 | 1.88 | 5.55 |
| 8 GB | 11FW | 2,560 | 0.37 | 2.87 | 7.72 |
| 8 GB | 8PMI | 2,560 | 0.38 | 2.88 | 7.67 |
| 8 GB | 8Q3O | 2,560 | 0.37 | 2.51 | 6.74 |
| 8 GB | 7SVH | 2,688 | 0.49 | 3.44 | 7.01 |
| 8 GB | 8BY8 | 2,688 | 0.49 | 3.68 | 7.49 |
| 8 GB | 8UC7 | 2,688 | 0.49 | 3.48 | 7.08 |
| 16 GB | 8TZ6 | 2,176 | 0.21 | 0.20 | 0.95 |
| 16 GB | 8Y1P | 2,176 | 0.21 | 0.20 | 0.96 |
| 16 GB | 9P95 | 2,176 | 0.21 | 0.20 | 0.95 |
| 16 GB | 8P1L | 2,304 | 0.23 | 0.22 | 0.96 |
| 16 GB | 8JB5 | 2,432 | 0.26 | 0.27 | 1.03 |
| 16 GB | 9OHC | 2,432 | 0.26 | 0.27 | 1.04 |
| 16 GB | 9PXR | 2,432 | 0.26 | 0.27 | 1.02 |
| 16 GB | 11FW | 2,560 | 0.28 | 0.32 | 1.15 |
| 16 GB | 8PMI | 2,560 | 0.28 | 0.33 | 1.17 |
| 16 GB | 8Q3O | 2,560 | 0.28 | 0.32 | 1.13 |
| 16 GB | 7SVH | 2,688 | 0.32 | 0.42 | 1.34 |
| 16 GB | 8BY8 | 2,688 | 0.32 | 0.40 | 1.27 |
| 16 GB | 8UC7 | 2,688 | 0.32 | 0.44 | 1.37 |
| 16 GB | 8EKT | 2,816 | 0.35 | 0.80 | 2.29 |
| 16 GB | 8RFG | 2,816 | 0.35 | 0.93 | 2.68 |
| 16 GB | 8VDP | 2,816 | 0.35 | 0.90 | 2.57 |
| 16 GB | 9QFJ | 2,816 | 0.35 | 0.90 | 2.58 |
| 16 GB | 8FCY | 3,200 | 0.48 | 2.22 | 4.63 |
| 16 GB | 8YY6 | 3,328 | 0.54 | 3.07 | 5.67 |
| 16 GB | 9EGK | 3,328 | 0.54 | 3.32 | 6.14 |
| 16 GB | 9Q9N | 3,328 | 0.54 | 4.25 | 7.87 |
| 16 GB | 9QBB | 3,328 | 0.54 | 3.61 | 6.68 |
| 16 GB | 27PT | 3,456 | 0.62 | 4.26 | 6.88 |
| 16 GB | 8FJP | 3,456 | 0.62 | 4.22 | 6.83 |
| 16 GB | 7FS5 | 3,584 | 0.67 | 6.62 | 9.94 |
| 16 GB | 8SF6 | 3,584 | 0.67 | 5.33 | 7.96 |
| 16 GB | 9LEZ | 3,584 | 0.68 | 6.73 | 9.84 |
| 24 GB | 7SVH | 2,688 | 0.31 | 0.31 | 1.00 |
| 24 GB | 8BY8 | 2,688 | 0.31 | 0.31 | 1.01 |
| 24 GB | 8UC7 | 2,688 | 0.31 | 0.31 | 1.01 |
| 24 GB | 8EKT | 2,816 | 0.36 | 0.36 | 1.01 |
| 24 GB | 8RFG | 2,816 | 0.36 | 0.35 | 0.99 |
| 24 GB | 8VDP | 2,816 | 0.36 | 0.35 | 0.99 |
| 24 GB | 9QFJ | 2,816 | 0.36 | 0.36 | 1.00 |
| 24 GB | 8FCY | 3,200 | 0.47 | 0.61 | 1.29 |
| 24 GB | 8YY6 | 3,328 | 0.53 | 0.70 | 1.30 |
| 24 GB | 9EGK | 3,328 | 0.53 | 0.73 | 1.37 |
| 24 GB | 9Q9N | 3,328 | 0.54 | 0.66 | 1.24 |
| 24 GB | 9QBB | 3,328 | 0.54 | 0.66 | 1.24 |
| 24 GB | 27PT | 3,456 | 0.59 | 0.81 | 1.37 |

| GPU memory | Target | Tokens | AlphaFit (h) | AF3 + UM (h) | Ratio |
|---|---|---:|---:|---:|---:|
| 24 GB | 8FJP | 3,456 | 0.59 | 0.82 | 1.38 |
| 24 GB | 7FS5 | 3,584 | 0.64 | 2.58 | 4.05 |
| 24 GB | 8SF6 | 3,584 | 0.64 | 2.35 | 3.67 |
| 24 GB | 9LEZ | 3,584 | 0.64 | 2.59 | 4.03 |
| 24 GB | 31HY | 3,712 | 0.70 | 3.73 | 5.34 |
| 24 GB | 9RT2 | 3,712 | 0.70 | 3.74 | 5.32 |
| 24 GB | 25XL | 4,096 | 0.90 | 5.85 | 6.52 |
| 24 GB | 26KB | 4,096 | 0.89 | 5.73 | 6.41 |
| 24 GB | 8FTY | 4,096 | 0.89 | 5.98 | 6.69 |
| 24 GB | 9MFV | 4,096 | 0.90 | 4.91 | 5.46 |
| 24 GB | 9QX5 | 4,352 | 1.07 | 9.71 | 9.04 |
| 24 GB | 9PWF | 4,480 | 1.17 | 11.59 | 9.93 |
| 24 GB | 8T7Z | 4,736 | 1.37 | 8.76 | 6.41 |
| 24 GB | 9DGP | 4,736 | 1.36 | 9.24 | 6.81 |
| 24 GB | 9JW1 | 4,864 | 1.42 | 13.22 | 9.29 |
| 24 GB | 9Z22 | 4,864 | 1.43 | 11.84 | 8.25 |
| 24 GB | 8E2H | 4,992 | 1.56 | 13.22 | 8.46 |
| 24 GB | 9ZA3 | 4,992 | 1.57 | 13.15 | 8.40 |
| 24 GB | 20YY | 5,248 | 1.97 | 17.60 | 8.92 |
| 24 GB | 33HM | 5,248 | 1.97 | 21.47 | 10.92 |
| 24 GB | 8S24 | 5,248 | 1.97 | 21.47 | 10.89 |
| 24 GB | 9BW6 | 5,248 | 1.98 | 21.24 | 10.75 |
| 24 GB | 9CZO | 5,248 | 1.97 | 17.96 | 9.12 |
| 40 GB | 8FCY | 3,200 | 0.25 | 0.25 | 1.01 |
| 40 GB | 8YY6 | 3,328 | 0.27 | 0.27 | 1.02 |
| 40 GB | 9EGK | 3,328 | 0.27 | 0.27 | 1.02 |
| 40 GB | 9Q9N | 3,328 | 0.27 | 0.27 | 1.01 |
| 40 GB | 9QBB | 3,328 | 0.27 | 0.27 | 1.01 |
| 40 GB | 27PT | 3,456 | 0.31 | 0.33 | 1.07 |
| 40 GB | 8FJP | 3,456 | 0.31 | 0.33 | 1.07 |
| 40 GB | 7FS5 | 3,584 | 0.34 | 0.36 | 1.07 |
| 40 GB | 8SF6 | 3,584 | 0.34 | 0.36 | 1.07 |
| 40 GB | 9LEZ | 3,584 | 0.34 | 0.36 | 1.08 |
| 40 GB | 31HY | 3,712 | 0.37 | 0.40 | 1.08 |
| 40 GB | 9RT2 | 3,712 | 0.37 | 0.40 | 1.08 |
| 40 GB | 25XL | 4,096 | 0.44 | 0.70 | 1.57 |
| 40 GB | 26KB | 4,096 | 0.44 | 0.70 | 1.57 |
| 40 GB | 8FTY | 4,096 | 0.44 | 0.70 | 1.56 |
| 40 GB | 9MFV | 4,096 | 0.45 | 0.70 | 1.56 |
| 40 GB | 9QX5 | 4,352 | 0.52 | 1.00 | 1.92 |
| 40 GB | 9PWF | 4,480 | 0.57 | 3.22 | 5.69 |
| 40 GB | 8T7Z | 4,736 | 0.65 | 1.90 | 2.93 |
| 40 GB | 9DGP | 4,736 | 0.65 | 1.90 | 2.92 |
| 40 GB | 9JW1 | 4,864 | 0.69 | 4.40 | 6.38 |
| 40 GB | 9Z22 | 4,864 | 0.69 | 4.41 | 6.40 |
| 40 GB | 8E2H | 4,992 | 0.75 | 6.34 | 8.49 |
| 40 GB | 9ZA3 | 4,992 | 0.74 | 6.37 | 8.57 |
| 40 GB | 20YY | 5,248 | 0.84 | 9.32 | 11.06 |
| 40 GB | 33HM | 5,248 | 0.85 | 9.43 | 11.15 |
| 40 GB | 8S24 | 5,248 | 0.84 | 9.33 | 11.07 |
| 40 GB | 9BW6 | 5,248 | 0.84 | 9.50 | 11.30 |
| 40 GB | 9CZO | 5,248 | 0.85 | 9.31 | 11.01 |

**Supplementary Table 9 | Inference time of the forced memory-saving path and of original AF3 below the original 40 GB limit.** All 37 targets that fit original AF3 on the A100; mean time per seed over five seeds, in minutes. Original AF3 compiles in the first seed only; the forced path plans and compiles in every seed, which accounts for much of the difference for small inputs. Difference, forced path relative to original AF3.

| Target | Type | Bucket | Original AF3 (min) | Forced path (min) | Difference (%) |
|---|---|---:|---:|---:|---:|
| 9T8G | single | 512 | 0.5 | 0.9 | +94 |
| 7HKC | single | 640 | 0.6 | 1.2 | +81 |
| 7XON | single | 640 | 0.6 | 1.2 | +80 |
| 8SM0 | complex | 640 | 0.6 | 1.2 | +79 |
| 9FZO | single | 640 | 0.6 | 1.1 | +79 |
| 9Y92 | single | 896 | 1.0 | 1.6 | +53 |
| 9MXB | complex | 1,024 | 1.3 | 1.8 | +40 |

| Target | Type | Bucket | Original AF3 (min) | Forced path (min) | Difference (%) |
| --- | --- | ---: | ---: | ---: | ---: |
| 8QL5 | complex | 1,152 | 1.6 | 2.1 | +38 |
| 8ZLS | complex | 1,152 | 1.6 | 2.1 | +38 |
| 9SE9 | complex | 1,152 | 1.6 | 2.1 | +38 |
| 8QED | single | 1,280 | 1.9 | 2.4 | +26 |
| 8TQM | single | 1,408 | 2.3 | 2.9 | +25 |
| 9VRC | single | 1,536 | 2.7 | 3.3 | +19 |
| 9VTN | single | 1,536 | 2.7 | 3.3 | +19 |
| 8FOR | complex | 1,664 | 3.3 | 3.9 | +17 |
| 8PHE | complex | 1,664 | 3.3 | 3.9 | +17 |
| 9PS3 | complex | 1,792 | 3.9 | 4.4 | +13 |
| 9SEA | single | 1,792 | 3.9 | 4.4 | +13 |
| 9MLY | complex | 2,048 | 5.1 | 5.6 | +10 |
| 9NO3 | complex | 2,048 | 5.1 | 5.6 | +10 |
| 8TZ6 | complex | 2,176 | 5.7 | 6.6 | +14 |
| 8Y1P | single | 2,176 | 5.8 | 6.6 | +14 |
| 9P95 | complex | 2,176 | 5.7 | 6.6 | +14 |
| 8P1L | single | 2,304 | 6.5 | 7.2 | +11 |
| 8JB5 | single | 2,432 | 7.4 | 8.3 | +12 |
| 9OHC | single | 2,432 | 7.4 | 8.2 | +12 |
| 9PXR | complex | 2,432 | 7.4 | 8.2 | +12 |
| 11FW | single | 2,560 | 8.5 | 9.0 | +5 |
| 8PMI | complex | 2,560 | 8.5 | 9.0 | +5 |
| 8Q3O | complex | 2,560 | 8.5 | 8.9 | +6 |
| 7SVH | complex | 2,688 | 9.4 | 10.1 | +8 |
| 8BY8 | complex | 2,688 | 9.4 | 10.1 | +8 |
| 8UC7 | complex | 2,688 | 9.4 | 10.1 | +8 |
| 8EKT | complex | 2,816 | 10.4 | 11.1 | +7 |
| 8RFG | single | 2,816 | 10.4 | 11.1 | +7 |
| 8VDP | single | 2,816 | 10.4 | 11.2 | +7 |
| 9QFJ | complex | 2,816 | 10.4 | 11.1 | +6 |

**Supplementary Table 10 | Byte-identity of default AlphaFit and original AF3 when original AF3 fits.** Same GPU and seeds (five seeds × five samples per target). Models are byte-identical when the ATOM and HETATM records, confidence files and ranking files match. The two non-identical targets at 16 GB (9MLY and 9NO3, 2,048 tokens) ran on the memory-saving path because the planner’s estimate for the original program (14.88 GiB) exceeded its usable budget (14.73 GiB).

| GPU memory | Targets byte-identical | Models byte-identical |
| --- | ---: | ---: |
| 8 GB | 10 of 10 | 250 of 250 |
| 16 GB | 18 of 20 | 450 of 500 |
| 24 GB | 30 of 30 | 750 of 750 |
| 40 GB | 37 of 37 | 925 of 925 |
| 141 GB | 8 of 8 | 200 of 200 |

**Supplementary Table 11 | Equivalence of AlphaFit and AF3 in the accuracy of top-ranked models.** Mean per-target difference (AlphaFit minus AF3) [90% confidence interval] in lDDT, TM-score and DockQ against the deposited structures. The first five rows compare methods on the same GPU: the memory-saving path forced below the original limit of the 40 GB GPU, and AlphaFit against AF3 with unified memory above each GPU’s original limit. The next four rows compare AlphaFit above each GPU’s original limit with original AF3 with the same seeds, run at 40 GB up to 3,072 tokens and at 141 GB above; the last row compares all targets between AlphaFit at 40 GB and original AF3 at 141 GB; for its 28 targets below the 40 GB limit AlphaFit ran the original program, so those targets form a cross-GPU control. The 8 and 16 GB budgets were set on the 24 GB GPU. Targets: scored targets and, in parentheses, complexes used for DockQ. Fifteen complexes are excluded (Supplementary Note 8). The prespecified equivalence margin is ±0.02; the asterisk marks the one interval that crosses it, for DockQ on the forced memory-saving path, caused by one 8PMI prediction with a different chain arrangement (Supplementary Note 8).

| Comparison | Targets (complexes) | lDDT | TM-score | DockQ |
| --- | ---: | --- | --- | --- |
| 40 GB, forced path vs original | 28 (11) | -0.0007 [-0.0017, 0.0004] | 0.0014 [-0.0050, 0.0077] | -0.0087 [-0.0219, 0.0045]* |
| 8 GB vs unified memory | 19 (9) | -0.0006 [-0.0012, 0.0000] | -0.0013 [-0.0037, 0.0011] | -0.0059 [-0.0139, 0.0021] |
| 16 GB vs unified memory | 21 (9) | 0.0008 [-0.0005, 0.0021] | 0.0006 [-0.0031, 0.0042] | -0.0062 [-0.0144, 0.0019] |

| Comparison | Targets (complexes) | lDDT | TM-score | DockQ |
| --- | --- | --- | --- | --- |
| 24 GB vs unified memory | 29 (13) | 0.0010 [-0.0005, 0.0025] | 0.0030 [-0.0014, 0.0073] | -0.0047 [-0.0106, 0.0012] |
| 40 GB vs unified memory | 25 (11) | 0.0012 [-0.0002, 0.0025] | 0.0003 [-0.0020, 0.0026] | -0.0032 [-0.0095, 0.0032] |
| 8 GB vs reference | 21 (9) | -0.0009 [-0.0023, 0.0005] | 0.0039 [-0.0011, 0.0089] | -0.0038 [-0.0081, 0.0006] |
| 16 GB vs reference | 30 (13) | -0.0009 [-0.0018, 0.0000] | 0.0011 [-0.0050, 0.0071] | -0.0087 [-0.0195, 0.0021] |
| 24 GB vs reference | 29 (13) | -0.0011 [-0.0021, -0.0001] | 0.0005 [-0.0050, 0.0060] | -0.0037 [-0.0075, 0.0001] |
| 40 GB vs reference | 28 (14) | -0.0005 [-0.0011, 0.0001] | -0.0074 [-0.0143, -0.0006] | 0.0000 [-0.0046, 0.0046] |
| 40 GB vs 141 GB original, all targets | 56 (25) | -0.0001 [-0.0006, 0.0004] | -0.0059 [-0.0098, -0.0019] | 0.0008 [-0.0023, 0.0038] |

**Supplementary Table 12 | Mean per-target difference from AF3 in confidence scores.** Mean difference [90% confidence interval] for the comparisons of Supplementary Table 11 and the controls of Supplementary Table 13. Margins: ±1 for mean pLDDT and ±0.02 for pTM and ipTM; asterisks mark intervals that cross the margin. ipTM includes complexes only.

| Comparison | Targets (complexes) | Mean pLDDT | pTM | ipTM |
| --- | --- | --- | --- | --- |
| 40 GB, forced path vs original | 28 (11) | 0.02 [-0.05, 0.09] | -0.0015 [-0.0058, 0.0028] | -0.0058 [-0.0182, 0.0066] |
| 8 GB vs unified memory | 19 (9) | 0.03 [-0.06, 0.12] | -0.0005 [-0.0021, 0.0011] | 0.0000 [-0.0031, 0.0031] |
| 16 GB vs unified memory | 21 (9) | 0.01 [-0.09, 0.11] | 0.0019 [-0.0012, 0.0050] | 0.0033 [0.0002, 0.0064] |
| 24 GB vs unified memory | 29 (13) | 0.05 [-0.03, 0.13] | 0.0028 [-0.0002, 0.0057] | 0.0023 [-0.0007, 0.0053] |
| 40 GB vs unified memory | 25 (11) | 0.07 [-0.03, 0.17] | 0.0024 [-0.0003, 0.0051] | 0.0027 [-0.0008, 0.0063] |
| 8 GB vs reference | 21 (9) | 0.05 [-0.01, 0.12] | 0.0007 [-0.0007, 0.0020] | -0.0002 [-0.0025, 0.0021] |
| 16 GB vs reference | 30 (13) | 0.02 [-0.04, 0.09] | -0.0021 [-0.0060, 0.0019] | -0.0054 [-0.0156, 0.0049] |
| 24 GB vs reference | 29 (13) | 0.10 [0.06, 0.13] | 0.0001 [-0.0007, 0.0009] | 0.0005 [-0.0011, 0.0020] |
| 40 GB vs reference | 28 (14) | 0.09 [0.05, 0.13] | 0.0002 [-0.0013, 0.0018] | 0.0020 [-0.0008, 0.0048] |
| 40 GB vs 141 GB original, all targets | 56 (25) | 0.04 [0.01, 0.08] | -0.0001 [-0.0010, 0.0008] | 0.0010 [-0.0006, 0.0027] |
| Control: AF3 seed vs seed, 40 GB | 28 (11) | 0.00 [-0.06, 0.06] | -0.0002 [-0.0011, 0.0007] | 0.0000 [-0.0026, 0.0026] |
| Control: AF3 seed sets S0 vs S1, 141 GB | 56 (25) | -0.04 [-0.08, 0.01] | -0.0010 [-0.0023, 0.0003] | 0.0001 [-0.0029, 0.0030] |
| Control: AF3 24 GB vs 40 GB, same seeds | 24 (9) | -0.01 [-0.01, 0.00] | -0.0001 [-0.0002, 0.0001] | 0.0000 [0.0000, 0.0000] |
| Control: AF3 40 GB vs 141 GB, same seeds | 28 (11) | 0.00 [-0.06, 0.06] | -0.0004 [-0.0014, 0.0006] | -0.0002 [-0.0017, 0.0013] |

**Supplementary Table 13 | Variation of original AF3 across seeds and GPUs, and AlphaFit against original AF3 at 141 GB.** Mean per-target difference [90% confidence interval] in top-ranked model scores; asterisks mark intervals that cross the ±0.02 margin.

| Comparison | Targets (complexes) | lDDT | TM-score | DockQ |
| --- | --- | --- | --- | --- |
| Control: AF3 seed vs seed, 40 GB | 28 (11) | -0.0009 [-0.0039, 0.0020] | -0.0034 [-0.0122, 0.0054] | 0.0000 [-0.0119, 0.0119] |
| Control: AF3 seed sets S0 vs S1, 141 GB | 56 (25) | 0.0002 [-0.0004, 0.0008] | 0.0048 [-0.0021, 0.0117] | 0.0051 [-0.0030, 0.0131] |
| Control: AF3 24 GB vs 40 GB, same seeds | 24 (9) | 0.0001 [-0.0001, 0.0002] | 0.0002 [-0.0001, 0.0005] | 0.0008 [-0.0006, 0.0021] |
| Control: AF3 40 GB vs 141 GB, same seeds | 28 (11) | 0.0003 [-0.0005, 0.0010] | -0.0043 [-0.0086, -0.0001] | 0.0018 [-0.0026, 0.0062] |
| 40 GB vs 141 GB original, all targets | 56 (25) | -0.0001 [-0.0006, 0.0004] | -0.0059 [-0.0098, -0.0019] | 0.0008 [-0.0023, 0.0038] |

**Supplementary Table 14 | AlphaFit’s differences from AF3 relative to AF3’s own seed-to-seed differences.** Median over targets of the per-target mean absolute difference, for AlphaFit against AF3 and for original AF3 between two seeds on the same targets, with the ratio and its 95% bootstrap interval. A ratio below 1 means AlphaFit is closer to AF3 than AF3 is to itself across seeds. In the last four comparisons (prespecified analysis 4), AlphaFit’s first seed set is compared with original AF3’s second seed set at 141 GB, against original AF3’s first and second seed sets.

| AlphaFit comparison | Metric | Targets | Median abs. Δ | Median abs. Δ, AF3 seeds | Ratio [95% CI] |
| --- | --- | ---: | ---: | ---: | ---: |
| 40 GB, forced path vs original | lDDT | 28 | 0.0007 | 0.0022 | 0.32 [0.20, 0.71] |
| 40 GB, forced path vs original | TM-score | 28 | 0.0022 | 0.0054 | 0.41 [0.27, 0.77] |
| 40 GB, forced path vs original | DockQ | 11 | 0.0040 | 0.0104 | 0.38 [0.11, 0.82] |
| 40 GB, forced path vs original | mean pLDDT | 28 | 0.11 | 0.20 | 0.56 [0.40, 0.78] |
| 40 GB, forced path vs original | 1 − model TM | 28 | 0.0017 | 0.0475 | 0.04 [0.01, 0.24] |
| 40 GB, forced path vs original | model Cα RMSD (Å) | 28 | 0.53 | 3.78 | 0.14 [0.07, 0.44] |
| 40 GB vs unified memory | lDDT | 25 | 0.0010 | 0.0022 | 0.45 [0.31, 0.67] |
| 40 GB vs unified memory | TM-score | 25 | 0.0010 | 0.0054 | 0.19 [0.00, 0.76] |
| 40 GB vs unified memory | DockQ | 11 | 0.0010 | 0.0104 | 0.10 [0.00, 0.29] |
| 40 GB vs unified memory | mean pLDDT | 25 | 0.12 | 0.20 | 0.59 [0.30, 1.39] |
| 40 GB vs unified memory | 1 − model TM | 25 | 0.0046 | 0.0475 | 0.10 [0.01, 0.94] |
| 40 GB vs unified memory | model Cα RMSD (Å) | 25 | 1.19 | 3.78 | 0.31 [0.10, 1.76] |
| 8 GB vs reference | lDDT | 21 | 0.0014 | 0.0028 | 0.50 [0.37, 1.00] |
| 8 GB vs reference | TM-score | 21 | 0.0020 | 0.0060 | 0.33 [0.23, 0.70] |
| 8 GB vs reference | DockQ | 9 | 0.0032 | 0.0098 | 0.33 [0.07, 0.64] |
| 8 GB vs reference | mean pLDDT | 21 | 0.12 | 0.20 | 0.60 [0.42, 0.86] |
| 8 GB vs reference | 1 − model TM | 21 | 0.0046 | 0.0700 | 0.06 [0.01, 0.22] |
| 8 GB vs reference | model Cα RMSD (Å) | 21 | 0.89 | 5.46 | 0.16 [0.08, 0.31] |
| 16 GB vs reference | lDDT | 30 | 0.0011 | 0.0030 | 0.37 [0.24, 0.64] |
| 16 GB vs reference | TM-score | 30 | 0.0025 | 0.0085 | 0.29 [0.18, 0.57] |
| 16 GB vs reference | DockQ | 13 | 0.0058 | 0.0104 | 0.56 [0.15, 0.82] |
| 16 GB vs reference | mean pLDDT | 30 | 0.13 | 0.24 | 0.56 [0.43, 0.79] |
| 16 GB vs reference | 1 − model TM | 30 | 0.0101 | 0.0871 | 0.12 [0.02, 0.43] |
| 16 GB vs reference | model Cα RMSD (Å) | 30 | 1.51 | 10.41 | 0.15 [0.06, 0.36] |
| 24 GB vs reference | lDDT | 29 | 0.0010 | 0.0034 | 0.29 [0.20, 0.55] |
| 24 GB vs reference | TM-score | 29 | 0.0016 | 0.0088 | 0.18 [0.09, 0.33] |
| 24 GB vs reference | DockQ | 13 | 0.0028 | 0.0080 | 0.35 [0.10, 0.84] |
| 24 GB vs reference | mean pLDDT | 29 | 0.15 | 0.23 | 0.62 [0.42, 0.80] |
| 24 GB vs reference | 1 − model TM | 29 | 0.0054 | 0.0967 | 0.06 [0.01, 0.33] |
| 24 GB vs reference | model Cα RMSD (Å) | 29 | 1.31 | 14.91 | 0.09 [0.05, 0.27] |
| 40 GB vs reference | lDDT | 28 | 0.0009 | 0.0034 | 0.26 [0.14, 0.53] |
| 40 GB vs reference | TM-score | 28 | 0.0010 | 0.0088 | 0.11 [0.06, 0.36] |
| 40 GB vs reference | DockQ | 14 | 0.0049 | 0.0084 | 0.58 [0.23, 1.30] |
| 40 GB vs reference | mean pLDDT | 28 | 0.13 | 0.27 | 0.49 [0.33, 0.72] |
| 40 GB vs reference | 1 − model TM | 28 | 0.0118 | 0.0901 | 0.13 [0.05, 0.38] |
| 40 GB vs reference | model Cα RMSD (Å) | 28 | 2.46 | 13.11 | 0.19 [0.11, 0.38] |
| 8 GB (S0) vs 141 GB AF3 (S1) | lDDT | 21 | 0.0026 | 0.0026 | 1.00 [0.65, 1.61] |

| AlphaFit comparison | Metric | Targets | Median abs. $\Delta$ | Median abs. $\Delta$, AF3 seeds | Ratio [95% CI] |
| --- | --- | ---: | ---: | ---: | ---: |
| 8 GB (S0) vs 141 GB AF3 (S1) | TM-score | 21 | 0.0050 | 0.0042 | 1.19 [0.80, 2.43] |
| 8 GB (S0) vs 141 GB AF3 (S1) | DockQ | 9 | 0.0154 | 0.0142 | 1.08 [0.93, 2.67] |
| 8 GB (S0) vs 141 GB AF3 (S1) | mean pLDDT | 21 | 0.24 | 0.21 | 1.12 [0.77, 1.35] |
| 8 GB (S0) vs 141 GB AF3 (S1) | 1 − model TM | 21 | 0.0702 | 0.0692 | 1.01 [0.94, 1.10] |
| 8 GB (S0) vs 141 GB AF3 (S1) | model Cα RMSD (Å) | 21 | 4.92 | 4.72 | 1.04 [0.94, 1.12] |
| 16 GB (S0) vs 141 GB AF3 (S1) | lDDT | 30 | 0.0029 | 0.0029 | 1.00 [0.78, 1.20] |
| 16 GB (S0) vs 141 GB AF3 (S1) | TM-score | 30 | 0.0083 | 0.0081 | 1.02 [0.66, 2.44] |
| 16 GB (S0) vs 141 GB AF3 (S1) | DockQ | 13 | 0.0162 | 0.0142 | 1.14 [1.02, 3.54] |
| 16 GB (S0) vs 141 GB AF3 (S1) | mean pLDDT | 30 | 0.22 | 0.23 | 0.97 [0.74, 1.15] |
| 16 GB (S0) vs 141 GB AF3 (S1) | 1 − model TM | 30 | 0.0965 | 0.0883 | 1.09 [0.91, 1.83] |
| 16 GB (S0) vs 141 GB AF3 (S1) | model Cα RMSD (Å) | 30 | 11.41 | 10.41 | 1.10 [0.92, 1.33] |
| 24 GB (S0) vs 141 GB AF3 (S1) | lDDT | 29 | 0.0030 | 0.0034 | 0.88 [0.71, 1.22] |
| 24 GB (S0) vs 141 GB AF3 (S1) | TM-score | 29 | 0.0070 | 0.0074 | 0.95 [0.62, 1.78] |
| 24 GB (S0) vs 141 GB AF3 (S1) | DockQ | 13 | 0.0158 | 0.0082 | 1.93 [0.92, 3.47] |
| 24 GB (S0) vs 141 GB AF3 (S1) | mean pLDDT | 29 | 0.21 | 0.23 | 0.88 [0.69, 1.21] |
| 24 GB (S0) vs 141 GB AF3 (S1) | 1 − model TM | 29 | 0.1163 | 0.0967 | 1.20 [0.93, 1.44] |
| 24 GB (S0) vs 141 GB AF3 (S1) | model Cα RMSD (Å) | 29 | 14.78 | 14.95 | 0.99 [0.93, 1.38] |
| 40 GB (S0) vs 141 GB AF3 (S1) | lDDT | 28 | 0.0031 | 0.0034 | 0.91 [0.77, 1.18] |
| 40 GB (S0) vs 141 GB AF3 (S1) | TM-score | 28 | 0.0104 | 0.0088 | 1.18 [0.91, 1.98] |
| 40 GB (S0) vs 141 GB AF3 (S1) | DockQ | 14 | 0.0227 | 0.0084 | 2.70 [0.85, 3.50] |
| 40 GB (S0) vs 141 GB AF3 (S1) | mean pLDDT | 28 | 0.24 | 0.27 | 0.88 [0.79, 1.16] |
| 40 GB (S0) vs 141 GB AF3 (S1) | 1 − model TM | 28 | 0.1010 | 0.0901 | 1.12 [0.97, 1.48] |
| 40 GB (S0) vs 141 GB AF3 (S1) | model Cα RMSD (Å) | 28 | 14.38 | 13.11 | 1.10 [0.94, 1.34] |

**Supplementary Table 15 | Differences from original AF3 with AlphaFit's code in one stage at a time.** Matched seeds and sample indices on the A100, four targets, 25 models per row (Supplementary Note 2). Pairs of values give the median and maximum across models; for pLDDT and PAE each model contributes its largest absolute per-atom or per-pair difference. Ranking score gives the largest absolute difference across models. The last column counts target–seed pairs whose top-ranked sample changed.

| AlphaFit code in | Models | Cα RMSD (Å) | pLDDT | PAE (Å) | Ranking score | Top sample changed |
| --- | ---: | ---: | ---: | ---: | ---: | ---: |
| No stage (all original) | 25 | 0 / 0 | 0 / 0 | 0 / 0 | 0 | 0 of 5 |
| Trunk | 25 | 0.53 / 10.5 | 5.34 / 15.22 | 4.2 / 9.9 | 0.0261 | 2 of 5 |
| Conditioning | 25 | 0.007 / 0.046 | 0.44 / 1.21 | 1.0 / 1.8 | 0.0005 | 1 of 5 |
| Sampling, level 0 | 25 | 0 / 0 | 0 / 0 | 0 / 0 | 0 | 0 of 5 |
| Sampling, level 2 | 25 | 0.007 / 0.035 | 0.43 / 0.80 | 0.8 / 2.1 | 0.0013 | 2 of 5 |
| Heads | 25 | 0 / 0 | 0.28 / 0.53 | 0.2 / 0.4 | 0.0001 | 0 of 5 |
| All stages | 25 | 0.53 / 10.5 | 5.32 / 15.19 | 4.2 / 10.0 | 0.0260 | 2 of 5 |

**Supplementary Table 16 | Differences between AlphaFit's code and original AF3 code in bfloat16 and float32.** Both codes ran as four stage programs at level 0 on the A100 with the first seed and five samples. Single and pair: relative difference of the trunk's single and pair representations, $\|\text{AlphaFit} - \text{AF3}\| / \|\text{AF3}\|$ (Frobenius norm). Cα RMSD: median and maximum over the five matched samples. Ranking score: largest absolute difference over samples. The last column states whether the top-ranked sample was the same.

| Target (tokens) | Precision | Single | Pair | Cα RMSD (Å) | Ranking score | Same top sample |
|---|---|---:|---:|---:|---:|---:|
| 9Y92 (896) | bfloat16 | 0.42% | 3.89% | 0.74 / 10.5 | 0.0040 | yes |
| 9Y92 (896) | float32 | 0.004% | 0.057% | 0.007 / 0.009 | 0.0001 | yes |
| 9VRC (1,536) | bfloat16 | 0.34% | 3.75% | 0.38 / 0.49 | 0.0105 | yes |
| 9VRC (1,536) | float32 | 0.011% | 0.19% | 0.056 / 0.069 | 0.0004 | yes |
| 8PHE (1,664) | bfloat16 | 1.40% | 5.74% | 2.30 / 8.11 | 0.0144 | no |
| 8PHE (1,664) | float32 | 0.029% | 0.64% | 0.13 / 0.24 | 0.0019 | yes |

**Supplementary Table 17 | Peak GPU memory by stage configuration on the 24 GB A30.** For 8PHE all 16 stage combinations were run; the table shows the configurations discussed in the text. Peaks in GiB from the memory curves (one seed, five samples, on-demand allocation). Stage columns give the peak within each AlphaFit stage window (a dash where the configuration has no separate stage). Inference time is AF3's reported time for the seed, including compilation. Stage columns can miss brief allocations at stage boundaries, which a 200 ms sampling interval catches in some runs only; the overall peaks are not affected.

| Target (tokens) | AlphaFit code in | Peak (GiB) | % of AF3 | Trunk | Cond. | Sampling | Heads | Inference (s) |
|---|---|---:|---:|---:|---:|---:|---:|---:|
| 9VRC (1,536) | original AF3 | 10.00 | 100 | — | — | — | — | 336 |
| 9VRC (1,536) | staged, original code | 8.69 | 87 | 8.69 | — | 8.35 | 8.46 | 334 |
| 9VRC (1,536) | trunk only | 8.47 | 85 | 5.87 | — | 8.35 | 8.47 | 314 |
| 9VRC (1,536) | conditioning only | 8.69 | 87 | 8.69 | 3.55 | 5.68 | 8.46 | 329 |
| 9VRC (1,536) | sampling only | 8.69 | 87 | 8.69 | — | 7.30 | 8.47 | 362 |
| 9VRC (1,536) | heads only | 8.69 | 87 | 8.69 | — | 8.35 | 6.17 | 337 |
| 9VRC (1,536) | all four (AlphaFit) | 5.87 | 59 | 5.87 | 2.01 | 5.10 | 5.61 | 335 |
| 8PHE (1,664) | original AF3 | 11.29 | 100 | — | — | — | — | 400 |
| 8PHE (1,664) | staged, original code | 9.94 | 88 | 9.94 | — | 9.30 | 9.69 | 395 |
| 8PHE (1,664) | trunk only | 9.69 | 86 | 6.63 | — | 9.30 | 9.69 | 382 |
| 8PHE (1,664) | conditioning only | 9.94 | 88 | 9.94 | 2.11 | 6.30 | 9.69 | 391 |
| 8PHE (1,664) | sampling only | 9.94 | 88 | 9.94 | — | 7.96 | 9.69 | 426 |
| 8PHE (1,664) | heads only | 9.94 | 88 | 9.94 | — | 9.30 | 7.00 | 402 |
| 8PHE (1,664) | all but trunk | 9.94 | 88 | 9.94 | 5.11 | 5.51 | 6.34 | 425 |
| 8PHE (1,664) | all but conditioning | 7.96 | 71 | 6.63 | — | 7.96 | 6.34 | 411 |
| 8PHE (1,664) | all but sampling | 6.63 | 59 | 6.63 | 5.12 | 6.30 | 6.33 | 375 |
| 8PHE (1,664) | all but heads | 9.69 | 86 | 6.63 | 5.12 | 5.51 | 9.69 | 402 |
| 8PHE (1,664) | all four (AlphaFit) | 6.63 | 59 | 6.63 | 5.12 | 5.51 | 6.34 | 405 |
| 8TZ6 (2,176) | original AF3 | 17.88 | 100 | — | — | — | — | 681 |

| Target (tokens) | AlphaFit code in | Peak (GiB) | % of AF3 | Trunk | Cond. | Sampling | Heads | Inference (s) |
|---|---|---:|---:|---:|---:|---:|---:|---:|
| 8TZ6 (2,176) | staged, original code | 16.43 | 92 | 16.43 | — | 13.69 | 14.34 | 689 |
| 8TZ6 (2,176) | trunk only | 14.34 | 80 | 7.79 | — | 13.69 | 14.34 | 683 |
| 8TZ6 (2,176) | conditioning only | 16.43 | 92 | 16.43 | 7.06 | 9.24 | 14.34 | 670 |
| 8TZ6 (2,176) | sampling only | 16.43 | 92 | 16.43 | — | 11.86 | 14.34 | 740 |
| 8TZ6 (2,176) | heads only | 16.43 | 92 | 16.43 | — | 13.69 | 9.01 | 693 |
| 8TZ6 (2,176) | all four (AlphaFit) | 7.88 | 44 | 7.79 | 7.07 | 7.32 | 7.88 | 713 |
| 11FW (2,560) | original AF3 | 20.62 | 100 | — | — | — | — | 993 |
| 11FW (2,560) | staged, original code | 19.85 | 96 | 19.85 | — | 17.60 | 18.43 | 1028 |
| 11FW (2,560) | trunk only | 18.43 | 89 | 9.51 | — | 17.60 | 18.43 | 948 |
| 11FW (2,560) | conditioning only | 19.85 | 96 | 19.85 | 8.91 | 11.90 | 18.43 | 1005 |
| 11FW (2,560) | sampling only | 19.85 | 96 | 19.85 | — | 15.59 | 18.43 | 1095 |
| 11FW (2,560) | heads only | 19.85 | 96 | 19.85 | — | 17.60 | 11.13 | 1023 |
| 11FW (2,560) | all four (AlphaFit) | 9.57 | 46 | 9.51 | 8.91 | 8.83 | 9.57 | 1009 |

**Supplementary Table 18 | XLA memory estimates by stage, in GiB, for original AF3 code and AlphaFit’s lowest-memory configuration, in that order.** Complex 8PHE padded to $K$ tokens, compiled on the A100.

| $K$ | Trunk | Conditioning + sampling | Heads |
|---:|---:|---:|---:|
| 2,048 | 14.2 / 3.0 | 13.1 / 4.1 | 12.5 / 2.3 |
| 3,072 | 26.8 / 5.7 | 24.2 / 7.1 | 23.5 / 5.2 |
| 4,096 | 47.2 / 10.1 | 40.8 / 11.2 | 38.7 / 9.3 |
| 5,120 | 54.5 / 15.8 | 63.3 / 16.3 | 65.2 / 14.5 |
| 6,144 | 78.2 / 22.8 | 90.8 / 22.4 | 93.9 / 20.8 |
| 7,168 | 106.1 / 31.0 | 123.3 / 29.5 | 127.8 / 28.4 |

**Supplementary Table 19 | Largest padded inputs estimated from the stage memory curves, with measured limits for comparison.** Rows of estimates vary the stages that use AlphaFit’s code; they are fits for one padded target on the A100. The last two rows are measured limits (main-text Table 1). Only the measured leave-one-out runs (Supplementary Table 17) test directly whether a stage must change. “<1,024” means no bucket in the search fitted.

| AlphaFit code in | 8 GB | 16 GB | 24 GB | 40 GB | 141 GB |
|---|---:|---:|---:|---:|---:|
| No stage | <1,024 | 1,664 | 2,560 | 3,840 | 7,296 |
| Trunk only | 1,280 | 2,176 | 2,816 | 3,840 | 7,296 |
| Heads only | <1,024 | 1,664 | 2,560 | 3,840 | 7,424 |
| All but the trunk | <1,024 | 1,664 | 2,560 | 3,840 | 8,192 |
| All but the heads | 1,536 | 2,304 | 2,944 | 3,840 | 7,296 |
| All but sampling (conditioning on) | 1,280 | 2,176 | 2,816 | 3,840 | 7,424 |
| All stages | 2,944 | 4,736 | 6,016 | 7,808 | 14,976 |
| Measured, original AF3 | 1,152 | 2,048 | 2,560 | 3,072 | 7,168 |
| Measured, AlphaFit | 2,944 | 4,736 | 5,376 | 7,424 | 14,848 |

**Supplementary Table 20 | Other methods that reduce the memory of protein structure prediction.** Several use strategies related to AlphaFit’s, but each differs in model, purpose or hardware, so their input limits are not directly comparable with AlphaFit’s. The last two rows run the official AF3 and are compared in this study. References are in the main text.

| Method | Model | Purpose | Main approach | Difference from AlphaFit |
| --- | --- | --- | --- | --- |
| Fold-CP (Lin et al., 2026) | Boltz | Training and inference on several GPUs | Splits pair, MSA and atom arrays across GPUs | Several GPUs; different model |
| FastFold (Cheng et al., 2024) | AlphaFold 2 | Training and inference on several GPUs | Splits the network’s computation across GPUs | Several GPUs; different model |
| MegaFold (La et al., 2025) | AF3 reproduction | Training | Memory-efficient attention and fused operators | Training rather than inference |
| AutoChunk (Zhao et al., 2024) | PyTorch models, including AlphaFold 2 | Single-GPU inference | Chooses automatically how to chunk operators | Different models; official AF3 uses JAX |
| OpenFold (Ahdritz et al., 2024) | AlphaFold 2 reproduction | Single-GPU inference (low-memory modes) | Chunking, low-memory attention and host offloading | Different model |
| LMI4Boltz (Litfin et al., 2025) | Boltz-2 | Single-GPU inference | In-place updates, chunking and host offloading | Closest in approach; different model |
| OpenFold3 (OpenFold Consortium, 2025) | AF3 reproduction | Single-GPU inference (low-memory mode) | Chunking, host offloading and fused triangle kernels | Different code and weights |
| Protenix-Mini (Gong et al., 2025) | Smaller version of an AF3 reproduction | Faster inference | Fewer network blocks and sampling steps | Different network and weights |
| LightNobel (Han et al., 2025) | ESMFold | Inference on a dedicated accelerator | Quantizes activations | Different model and hardware |
| SimpleFold2 (Wang et al., 2026) | Transformer co-folding model | Training and inference | Replaces the Pairformer and pair representation with general-purpose transformer blocks | Different architecture and weights |
| AF3 with unified memory (Google DeepMind, 2024) | Official AF3 | Single-GPU inference | Moves data between host and GPU on demand | Baseline in this study |
| **AlphaFit** | **Official AF3** | **Single-GPU inference** | Separate stages, block-wise updates, host-resident pair and a memory planner | – |
